# Benchmarking the Detectability of AI-Generated Proteins

**DOI:** 10.64898/2026.12.11.773477

**Authors:** Tia Pope

**Affiliations:** Department of Computer Science North Carolina A&T State University Greensboro, NC 27411

## Abstract

Generative protein models are often evaluated through downstream measures, leaving open whether their outputs retain recognizable traces of the generation process. We study this question using sequences from ProtGPT2 and EvoDiff, with SwissProt as a natural reference and RandSeq as a nonlearned control. Our benchmark first examines physico-chemical properties and amino-acid composition, then tests whether ESM-2 embeddings encode additional source information. Classifiers achieve up to 0.92 accuracy with interpretable features and exceed 0.96 with ESM-2 embeddings. Although both AI generators are closer to SwissProt than the random controls, their outputs remain distinguishable. ProtGPT2 shows broader physico-chemical variation, whereas EvoDiff overlaps more closely with SwissProt. These results establish detectability as a sequence-level measure of generator behavior rather than biological quality. [Supplemental Code and Data](https://github.com/Consequence-Lab/2026-NeurIPS-GEM-ProteinDetectability).

## 1 Introduction

Generative models can now produce entire libraries of synthetic proteins that resemble natural ones (1; 2; 3). But this progress raises a critical question: can we reliably distinguish algorithmic sequences from those refined by evolution — and what are the implications if we cannot? Protein generators may retain source-specific patterns in their outputs. We call these patterns generator fingerprints. Their presence provides evidence of detectability. Likewise, similarity to natural proteins is not required for successful de novo design (5). We therefore study detectability as a property of generated sequence distributions rather than a measure of biological quality. We contribute a sequence-level benchmark of generator fingerprints in protein models. The study compares interpretable sequence features with ESM-2 representations. We evaluate natural–synthetic discrimination and source attribution as measures of detectability.

### Connections to Prior Work

Most protein ML benchmarks, such as TAPE and FLIP, have focused on downstream functional prediction or structural generalization (17; 18). In contrast, discriminator-style evaluation has been central in other areas of machine learning, from GANs (19) to broader evaluations of generative models (20; 21). By adapting this principle to protein design, detectability complements existing frameworks and fills a gap in the measurement of realism.

## 2 Methods

### Dataset Construction

We selected SwissProt sequences (6) of length 100, 150 and 200 residues, yielding 399 natural references. Each synthetic source contributed up to 100 sequences at each length. The complete dataset contains 1,599 sequences drawn from SwissProt, ProtGPT2 (1), EvoDiff (3), and two RandSeq controls (7). The controls preserve simple amino-acid statistics without learning from protein data. Reproducibility materials are linked in **Appendix A**.

### Sequence Generation

ProtGPT2 sequences were sampled unconditionally from a blank prompt using *k* = 950 and a repetition penalty of 1.2 (1). EvoDiff sequences were obtained from EvoDiff-Seq-OADM 38M (3) through its public Hugging Face Spaces interface (4). The interface exposes the model and target length. Neither generator received a conditioning sequence. Each of the generators were used for unconditional *de novo* sequence generation rather than sequence-conditioned design.

### Feature Representations

Each protein was represented using three complementary modalities (**Figure 1**). (i) biochemical descriptors derived via ProtParam (e.g., molecular weight, isoelectric point, GRAVY hydropathy, stability indices) (8); (ii) amino acid composition vectors (20-dimensional frequency encoding); and (iii) pretrained ESM-2 embeddings (1280-dimensional) (9). Features were assembled into matrices (*_features.csv and .npy files in supplement) and indexed by generator and sequence length to ensure reproducibility.

**Figure 1:**
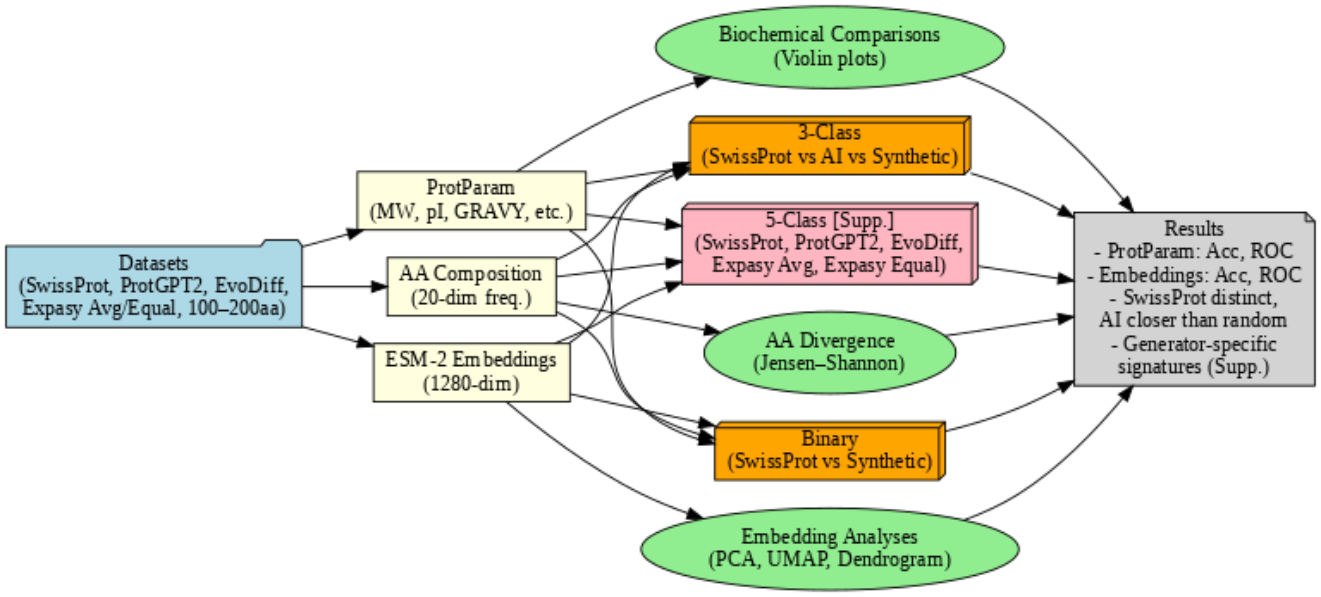
Benchmark framework for protein sequence detectability. Natural (SwissProt), AI-generated (ProtGPT2, EvoDiff), and random sequences are analyzed via biochemical features, amino acid composition, and embeddings, with classification for quantitative comparisons of detectability.

### Classification Tasks

We considered four regimes: (i) binary (SwissProt vs all generated sequences), (ii) three-class (SwissProt vs AI vs random synthetic), (iii) four-class (SwissProt, ProtGPT2, EvoDiff, combined Expasy controls), and (iv) five-class (SwissProt, ProtGPT2, EvoDiff, Expasy-Avg, Expasy-Equal). For each regime, we compared Random Forest (200–500 estimators, depth varied) (10) and multinomial Logistic Regression (scaled inputs, saga solver, max_iter=2000) (11). We tuned the hyperparameters via a small inner grid search.

### Cross-Validation and Evaluation

CD-HIT grouped sequences using a 90% global identity threshold (12; 13). Cluster identifiers were passed to repeated StratifiedGroupKFold (14), preventing members of the same cluster from crossing folds. Models were tuned within the training folds. We report pooled out-of-fold metrics with bootstrap 95% confidence intervals. Each outer fold was tuned using a small inner cross-validation. We also evaluated the final models on a held-out test set. It contained 320 sequences, or 20% of the dataset: 240 generated and 80 SwissProt. This set was excluded from hyperparameter selection. We report accuracy, balanced accuracy, macro-F1, ROC-AUC and average precision (16). We computed 95% confidence intervals using stratified bootstrap resampling of the pooled predictions (15). Results are saved at the fold, class and repeat levels.

## 3 Detectability of Synthetic Proteins

### Binary Classification (SwissProt vs Generated)

Across repeated stratified group cross-validation, performance depended on the representation and classifier (**Figure 2**). Logistic regression on ESM-2 embeddings produced the highest mean ROC-AUC (*≈* 0.99) and AUPRC, indicating near-perfect linear separability between natural and generated sequences. Random forests showed comparable accuracy (*≈* 0.97) but with slightly greater variance across folds. Confidence intervals from stratified bootstrapping confirmed robustness of the results, with ROC-AUC 95% CI widths typically within ±0.05 (**Table 1**).

**Figure 2:**
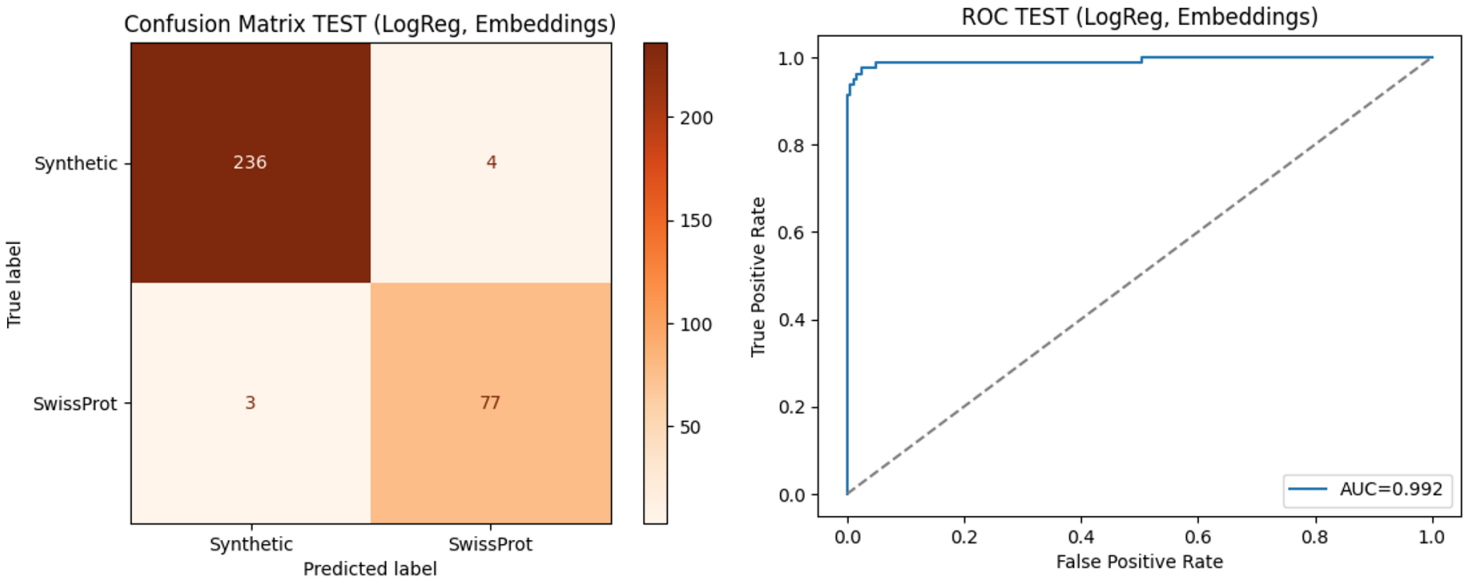
Confusion matrix on the left and ROC curve (embeddings, test set) on the right showing reliable separation of SwissProt (natural) vs generated sequences (AUC *≈* 0.99)

**Table 1:** Performance comparison of RandomForest and Logistic Regression across Embeddings vs ProtParam+AA.

| **Dataset / Mode** | **RandomForest** |  |  | **LogReg** |  |  |
|  | Accuracy | ROC-AUC | Macro-F1 | Accuracy | ROC-AUC | Macro-F1 |
|---|---|---|---|---|---|---|
| Embeddings (CV) | 0.974 | 0.991 | 0.965 | 0.978 | 0.994 | 0.970 |
| Embeddings (Test) | 0.969 | 0.993 | 0.958 | 0.978 | 0.992 | 0.971 |
| ProtParam+AA (CV) | 0.880 | 0.924 | 0.819 | 0.751 | 0.622 | 0.429 |
| ProtParam+AA (Test) | 0.922 | 0.960 | 0.884 | 0.752 | 0.612 | 0.429 |

### Feature vs Embedding Representations

ProtParam and amino acid composition features yielded weaker detection than embeddings. Feature-based logistic regression plateaued around 0.75 accuracy, while random forests reached *≈* 0.92. In contrast, embeddings consistently achieved *≥* 0.96 across models. This gap suggests that high-dimensional pretrained embeddings capture generator-specific biases not easily expressed in simple biochemical statistics (**Figure 3**).

**Figure 3:**
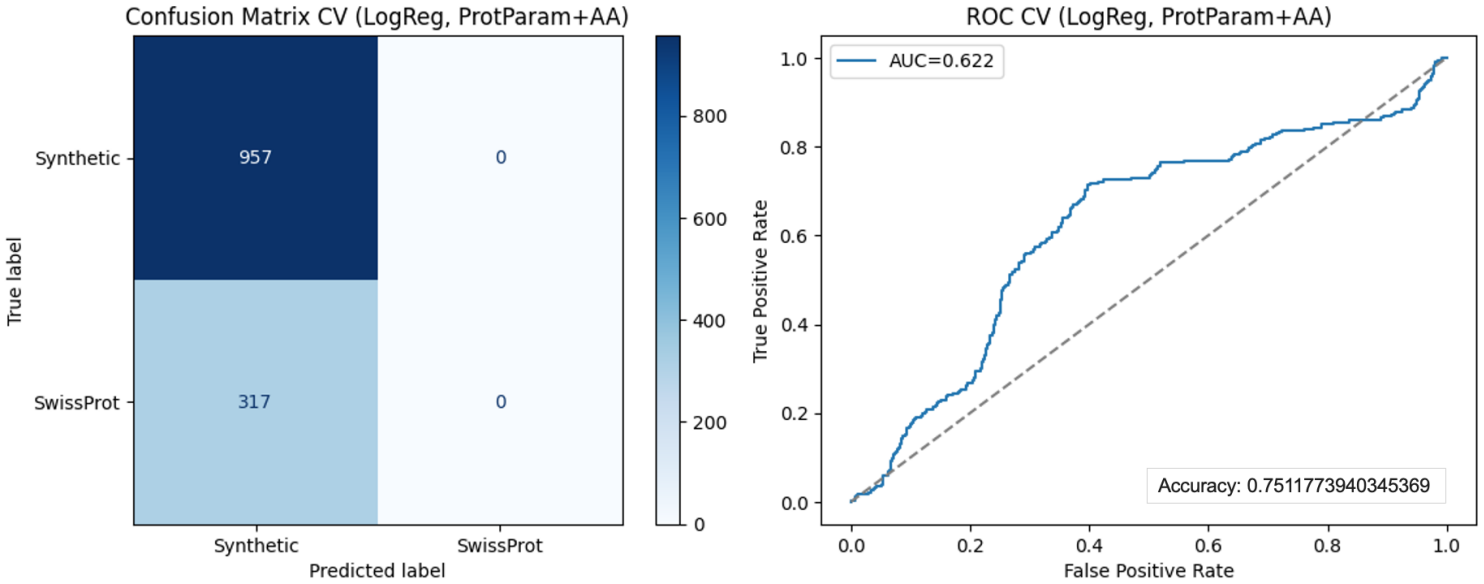
Binary classification with ProtParam+AA features (LogReg, CV). Performance is limited (accuracy *≈* 0.75, ROC–AUC *≈* 0.62), highlighting weaker detectability compared to embeddings.

### Interpretable Fingerprints

Generator effects were significant for GRAVY (*p* < .001), aromaticity (*p* = .003), instability (*p* = .004), and isoelectric point (*p < .*001). Molecular weight did not differ after length matching (*p* = .265). ProtGPT2 showed broader hydropathy and instability distributions. It also had the largest composition distance from SwissProt (JSD = .053). EvoDiff showed greater overlap with SwissProt (JSD = .042). Full distributions appear in Appendix C–D.

### Tri-Class Classification (SwissProt vs AI vs Random)

Extending to three classes, embeddings enabled clear separation of random baselines from both SwissProt and AI-generated proteins, with macro-F1 *≈* 0.95 and accuracy *≈* 0.96 (**Figure 4A**, **Table 2**). ProtParam features with random forests achieved respectable performance (accuracy *≈* 0.88), while logistic regression collapsed near chance (*≈* 0.53). These results show that embeddings distinguish the three groups.

**Figure 4:**
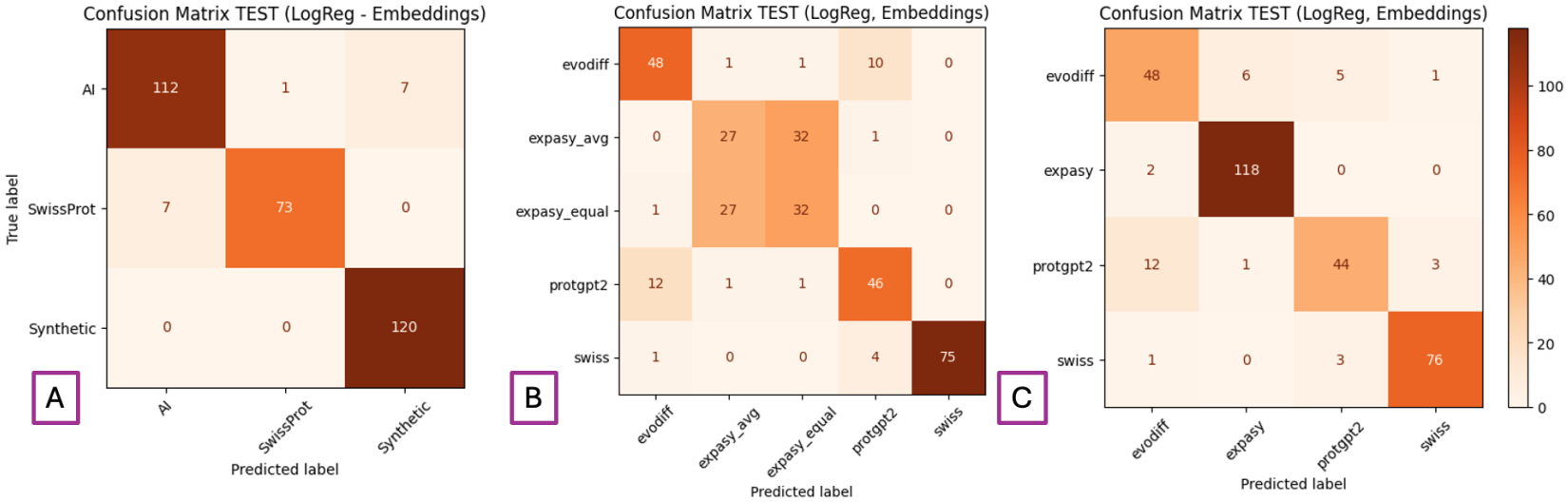
Confusion matrices reveal separability of random controls and overlap of AI with SwissProt.

**Table 2:** Performance comparison of RandomForest and Logistic Regression(LogReg) across Embeddings vs ProtParam+AA (biochemical and amino acid features) for tri-class classification.

| **Dataset / Mode** | **RandomForest** |  |  |  | **LogReg** |  |  |  |
|  | Accuracy | Macro-Prec. | Macro-Rec. | Macro-F1 | Accuracy | Macro-Prec. | Macro-Rec. | Macro-F1 |
|---|---|---|---|---|---|---|---|---|
| Embeddings (CV) | 0.963 | 0.965 | 0.961 | 0.963 | 0.959 | 0.961 | 0.958 | 0.959 |
| Embeddings (Test) | 0.956 | 0.958 | 0.951 | 0.955 | 0.953 | 0.958 | 0.949 | 0.952 |
| ProtParam+AA (CV) | 0.888 | 0.890 | 0.860 | 0.868 | 0.515 | 0.381 | 0.456 | 0.373 |
| ProtParam+AA (Test) | 0.884 | 0.900 | 0.850 | 0.859 | 0.536 | 0.393 | 0.475 | 0.394 |

### Multi-Class Classification (Generator-Specific)

The five-class task (SwissProt, ProtGPT2, EvoDiff, Expasy_Avg, Expasy_Equal; **Figure 4**) further revealed distinct detectability signatures. While Expasy sequences were trivially separated from natural proteins, the model failed to reliably distinguish Expasy_Avg from Expasy_Equal (test accuracy *≈* 0.71 with embeddings), leading to confusion with ProtGPT2 (**Figure 4B**). When the Expasy variants were merged into a single class, performance improved substantially (**Figure 4C**), yielding *≈* 0.90 accuracy with embeddings. By contrast, ProtParam features dropped to *≈* 0.82 with random forests and *≈* 0.38 with logistic regression, underscoring the limitations of low-dimensional statistics compared to embeddings.

### Per-Class Analysis

Per-class metrics (**Table 3**, with Expasy sequences combined as single class) highlight asymmetric detectability. Random Expasy controls were the easiest to distinguish, while EvoDiff sequences often yielded borderline cases that confused both RF and LR classifiers. SwissProt recall was consistently high in embedding space but more fragile with ProtParam features. These asymmetries are consistent with the embedding visualizations in **Appendix B, Figures 6-8**, where EvoDiff overlaps with SwissProt.

**Table 3:** Performance comparison of RandomForest and Logistic Regression (LogReg) across Embeddings vs ProtParam+AA (biochemical and amino acid features) for multi-class classification.

| **Dataset / Mode** | **RandomForest** |  |  |  | **LogReg** |  |  |  |
|  | Accuracy | Macro-Prec. | Macro-Rec. | Macro-F1 | Accuracy | Macro-Prec. | Macro-Rec. | Macro-F1 |
|---|---|---|---|---|---|---|---|---|
| Embeddings (CV) | 0.885 | 0.859 | 0.854 | 0.856 | 0.903 | 0.886 | 0.877 | 0.880 |
| Embeddings (Test) | 0.866 | 0.833 | 0.830 | 0.832 | 0.894 | 0.876 | 0.867 | 0.870 |
| ProtParam+AA (CV) | 0.812 | 0.771 | 0.767 | 0.768 | 0.382 | 0.134 | 0.256 | 0.150 |
| ProtParam+AA (Test) | 0.824 | 0.782 | 0.781 | 0.780 | 0.382 | 0.239 | 0.257 | 0.157 |

### Uncertainty and Robustness

Bootstrap intervals were narrow for the embedding-based models, indicating stable performance across the evaluated samples.

## 4 Discussion

### Interpretation

ProtGPT2 and EvoDiff more closely resemble SwissProt than the random controls, but both retain source-specific fingerprints. ProtGPT2 differs most clearly in hydropathy, instability and amino-acid composition. EvoDiff shows greater overlap with SwissProt. Separation is strongest in ESM-2 space, showing that detectability depends on the representation (**Figure 5**). The collapse of Expasy_Avg and Expasy_Equal in both clustering and classification illustrates how synthetic baselines can overlap—posing challenges in some cases—yet still leaving residual signals that distinguish them from natural proteins.

**Figure 5:**
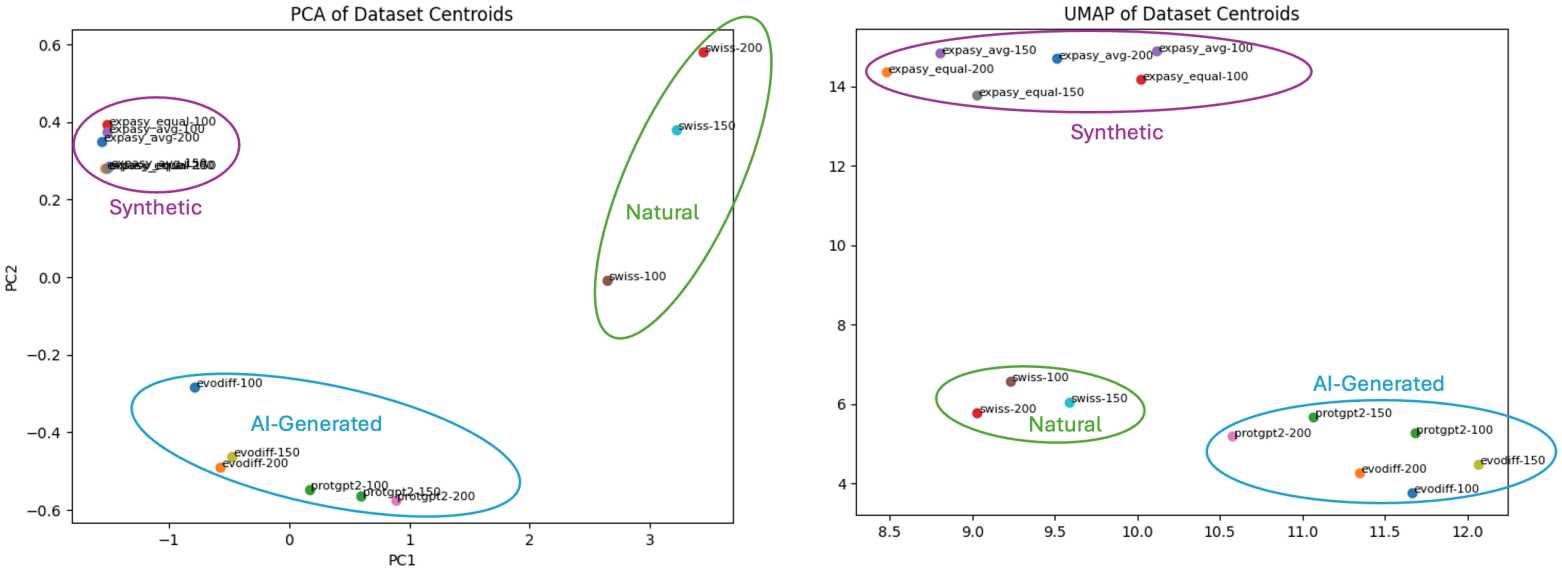
PCA (left) and UMAP (right) of dataset centroids showing clear separation of natural, AI-generated, and random sequences, with AI-generated clustering closer to natural proteins.

### Implications for Design and Safety

Detectability can expose generator biases that aggregate quality measures miss. It may complement existing computational assessments by identifying distributional differences that warrant further investigation before experimental evaluation. However, false positives may incorrectly associate natural sequences with generated sources, while false negatives may obscure sequence provenance. Detectability should not be treated as a quality or safety threshold, as it neither establishes biological function nor measures immunogenicity. As generative models advance, decreasing detectability may also raise questions for provenance and biosecurity (22; 23).

### Limitations and Future Directions

Scaling remains a challenge. Generating ESM-2 embeddings required 2–5 minutes per dataset on an A100 GPU (24), while feature computation was faster but less informative. Model training took 10–20 minutes, meaning large-scale evaluations will demand careful compute allocation. Natural reference data are finite, whereas generators can produce unlimited samples. We therefore use a fixed, length-matched reference and limit our conclusions to the sampled Expasy, ProtGPT2 and EvoDiff distributions. Future work should test stricter identity thresholds and family-held-out splits. Experimental validation could then examine whether detectability relates to folding or function. Additional limitations and future research are discussed in **Appendix G**.

## 5 Conclusion

ProtGPT2 and EvoDiff sequences remain distinguishable from SwissProt, despite resembling the natural reference more closely than the Expasy RandSeq controls do. ProtGPT2 differs most in physico-chemical properties and amino acid composition, whereas EvoDiff more closely overlaps SwissProt. ESM-2 embeddings yield the strongest separation, indicating detectable differences beyond summary sequence statistics. These results support detectability as an in silico measure of distributional fidelity, while the associated features reveal generator-specific fingerprints. Future work can extend this benchmark to additional generators and determine whether these fingerprints correspond to experimentally meaningful differences.

## A Reproducibility & Ethics

All experiments were conducted using Python notebooks, with supporting materials provided in the [supplementary repository](https://github.com/Consequence-Lab/2026-NeurIPS-GEM-ProteinDetectability). Six sequences were excluded from the interpretable feature dataset as a precautionary biosecurity measure. These exclusions do not imply confirmed biological activity. The study involved no human subjects or experimental synthesis. Generated sequences were used for computational evaluation and should not be interpreted as functional designs.

## B Results Extended

To complement the results in the main text, we include detailed confusion matrices for the four-class task after merging Expasy variants into a single class. **Figure 6** shows Random Forest models trained on biochemical features and amino acid composition, while **Figure 7** shows Logistic Regression models trained on ESM-2 embeddings.

**Figure 6:**
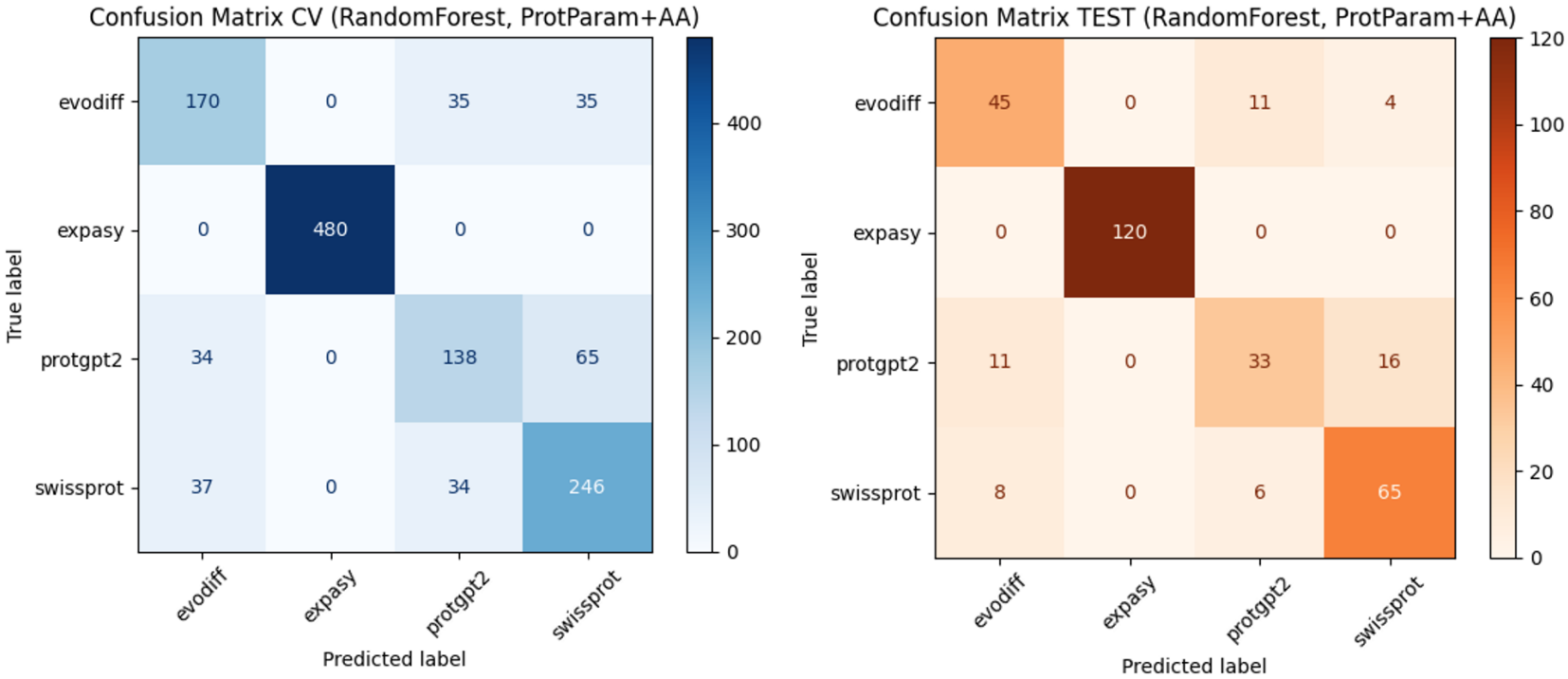
Confusion matrices reveal less than favorable performance of the multi-class classifier for the 5 datasets where Expasy sets were combined.

**Figure 7:**
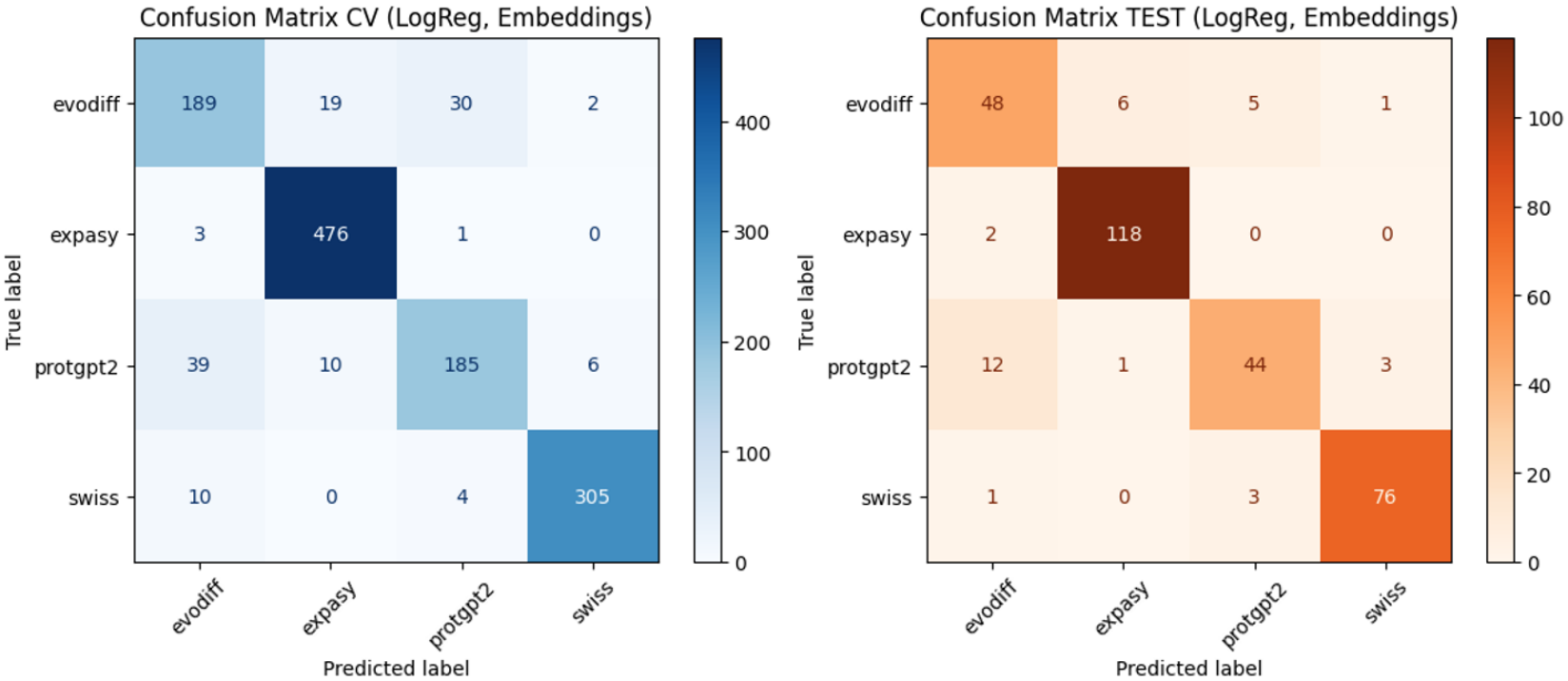
Comparison of the Multi-class classifier with CV (left) and TEST (right) states.

Feature-based classifiers (**Figure 6**) achieve moderate accuracy but display substantial misclassification, particularly between EvoDiff and ProtGPT2. SwissProt recall remains inconsistent, reflecting the limited resolution of low-dimensional features. By contrast, embedding-based classifiers (**Figure 7**) achieve much stronger separability, with high accuracy across classes and only minor confusion between SwissProt and EvoDiff. Expasy sequences are consistently the easiest to identify under both regimes.

In addition to confusion matrices, we also examined learning curves to assess training dynamics across model types (**Figure 8**). For embedding-based models (Logistic Regression and Random Forest), training and validation scores remain high and closely aligned, indicating stable generalization and low overfitting. In contrast, feature-based models using ProtParam and amino acid composition display lower ceilings and larger gaps between training and validation performance, highlighting weaker generalizability and noisier feature signals.

**Figure 8:**
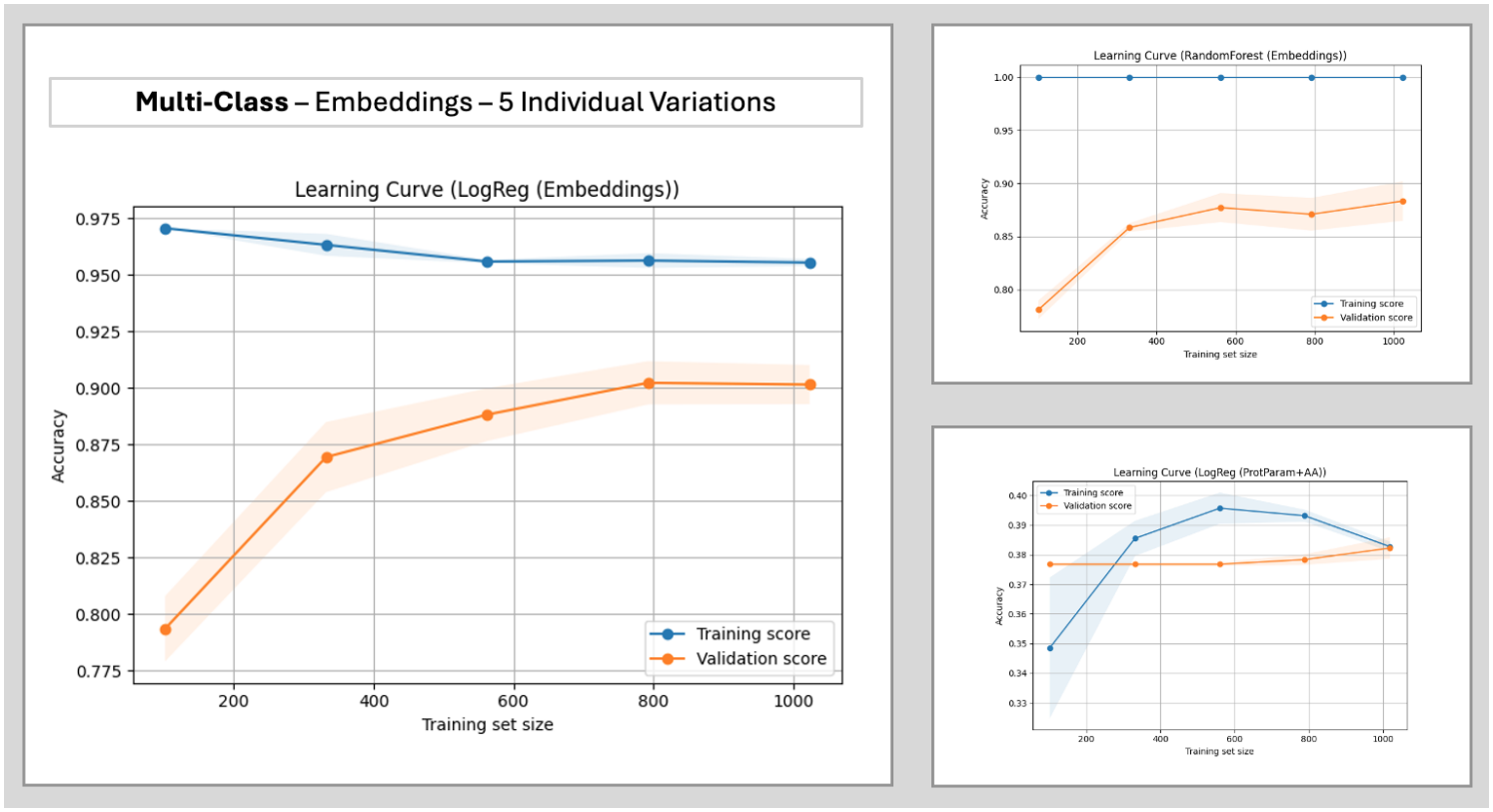
Display of learning curves applicable to the Multi-class classifier. (Left) Training and validation scores plotted for the LogReg with Embeddings, (Top Right) Training and validation scores plotted for the RandomForest with Embeddings and (Bottom Right) Training and validation scores plotted for the LogReg with the ProtParam and Amino Acid Features.

Together, **Figures 6–8** show that while feature-based models can partially distinguish between natural and synthetic proteins, embeddings provide both higher absolute performance and more consistent training behavior, underscoring their robustness as a representation for detectability tasks.

## C Analysis 1 - Physico-chemical Property Distributions

To evaluate whether differences between protein sequence generators are detectable, we compared distributions of five key physico-chemical properties (aromaticity, GRAVY index, instability index, isoelectric point, and molecular weight) across sequence lengths (100, 150, 200 residues) and generators (Swissprot, EvoDiff, ProtGPT2, Expasy_avg, Expasy_equal). Violin plots were used to visualize the density and spread of values, with summary statistics included for context. Note, we categorize proteins from the Uniprot Swissprot dataset as a generator for ease of explanation purposes. It is not a set of generated sequences, however we are comparing them to those that are.

### Aromaticity

Swissprot and EvoDiff overlap closely, suggesting evolutionary-based models replicate natural aromaticity patterns. ProtGPT2 produces a broader spread with higher outliers, while Expasy_avg and Expasy_equal collapse to fixed values.

Likely detectable features — natural-like (Swissprot/EvoDiff) vs. exploratory (ProtGPT2) vs. static (Expasy) distributions are clearly separable (**Figure 9**).

**Figure 9:**
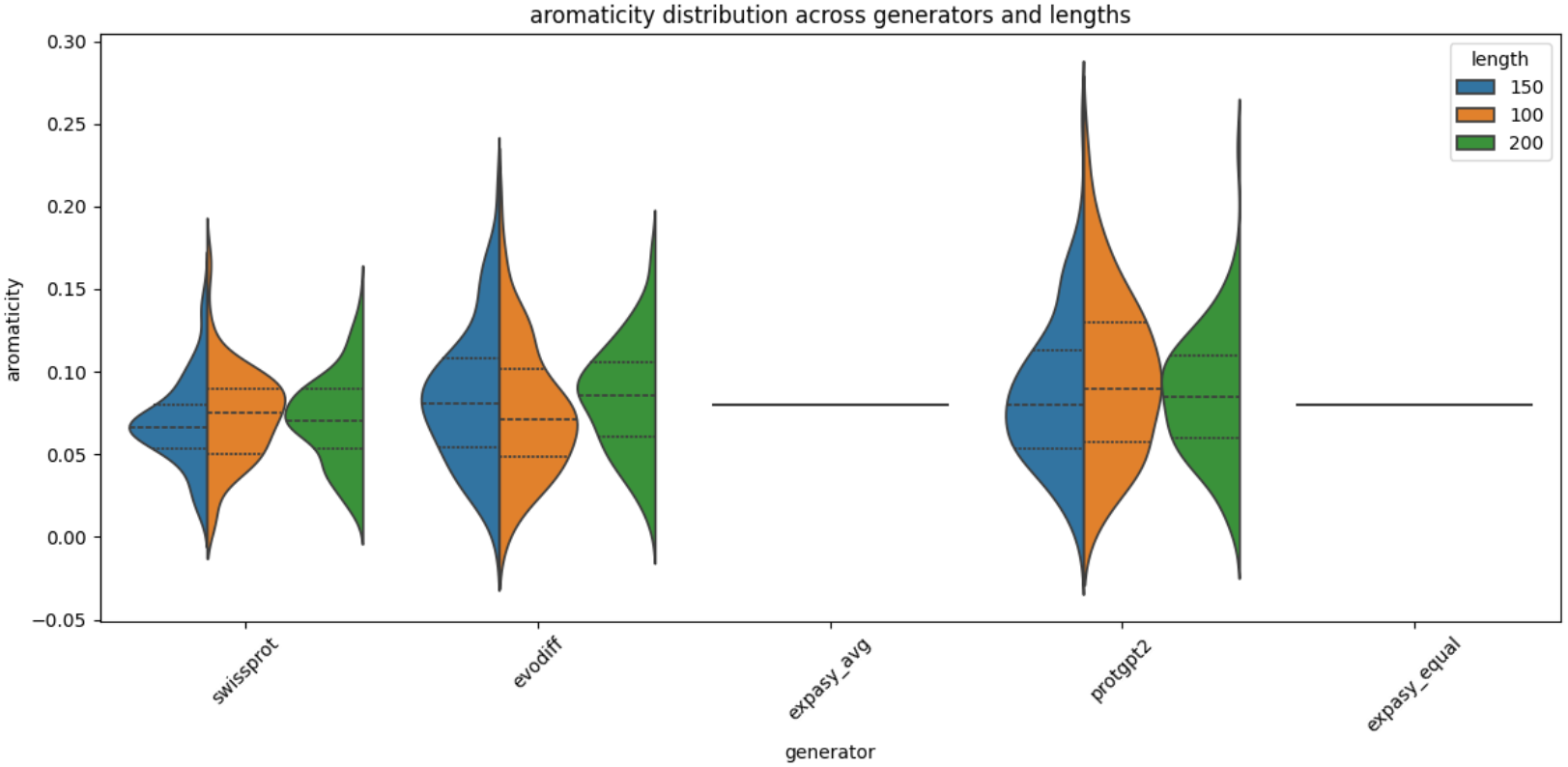
Distribution of aromaticity across generators and lengths. Natural-like models (Swissprot/EvoDiff) overlap, ProtGPT2 shows broader spread, Expasy values remain fixed.

**Figure 10:**
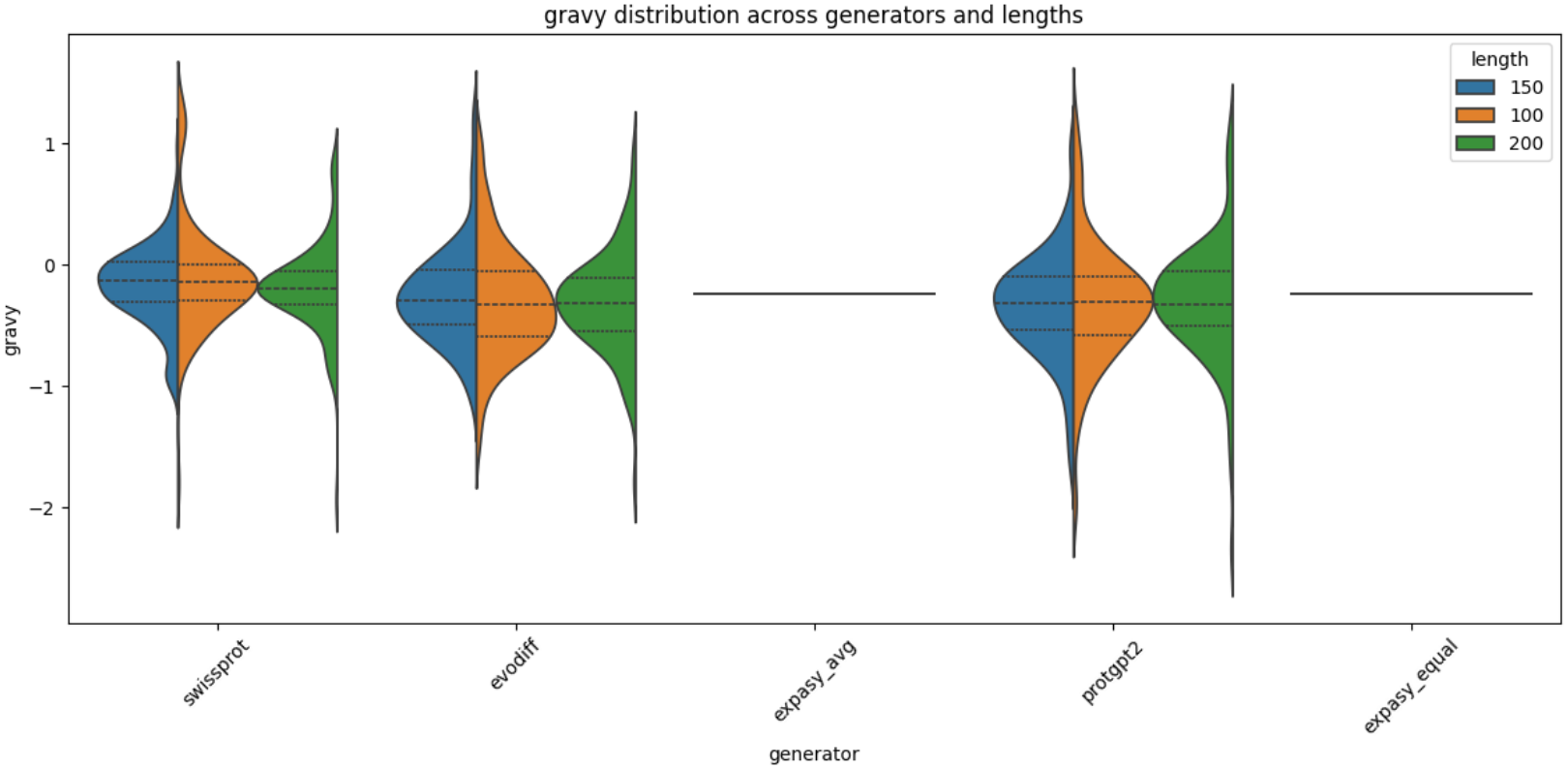
Hydropathy distributions reveal mostly hydrophilic profiles; ProtGPT2 introduces broader variability, while Expasy models collapse to constants.

**Figure 11:**
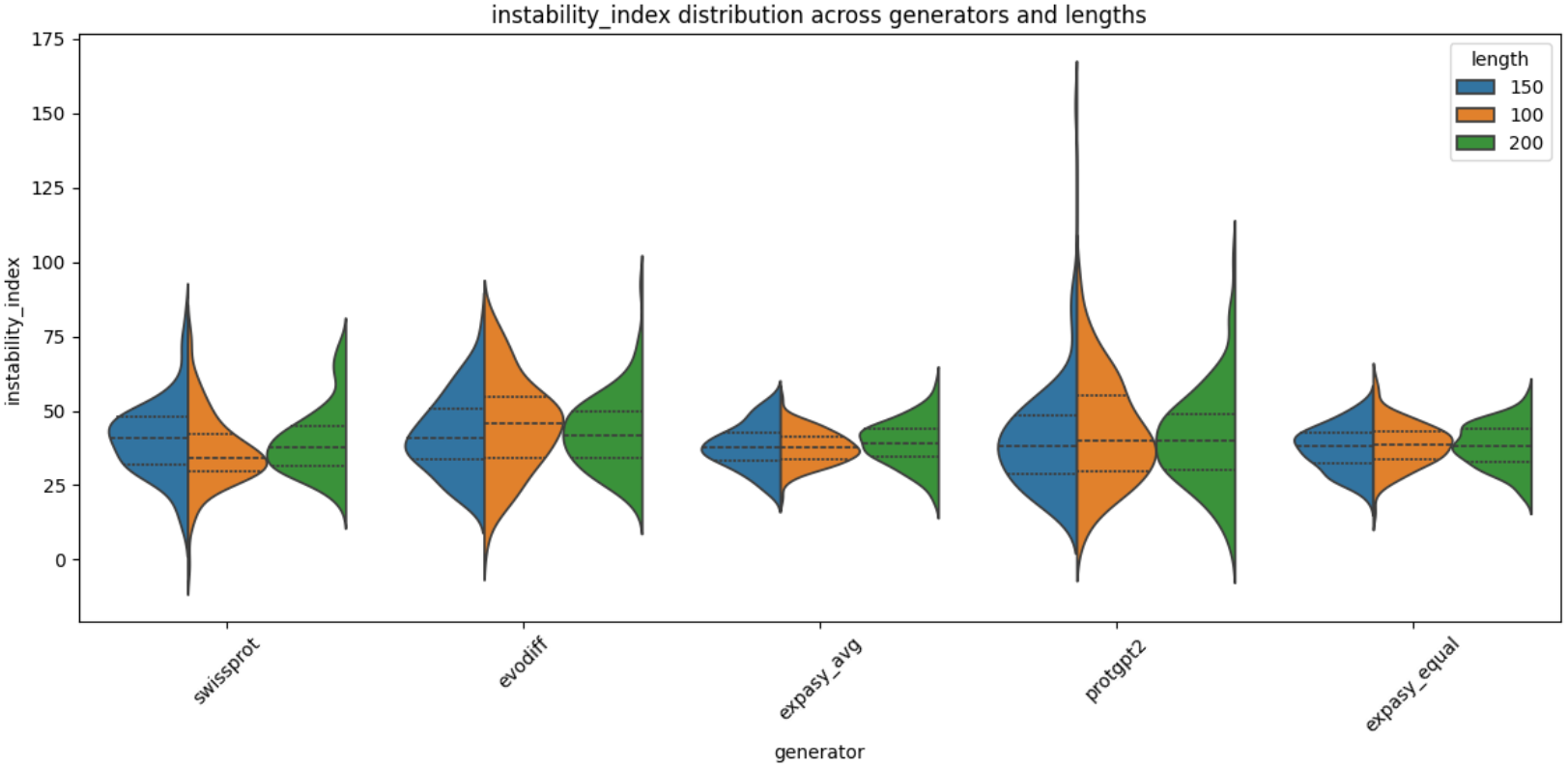
Swissprot/EvoDiff cluster around stable ranges, ProtGPT2 produces unstable outliers, and Expasy distributions are fixed.

**Figure 12:**
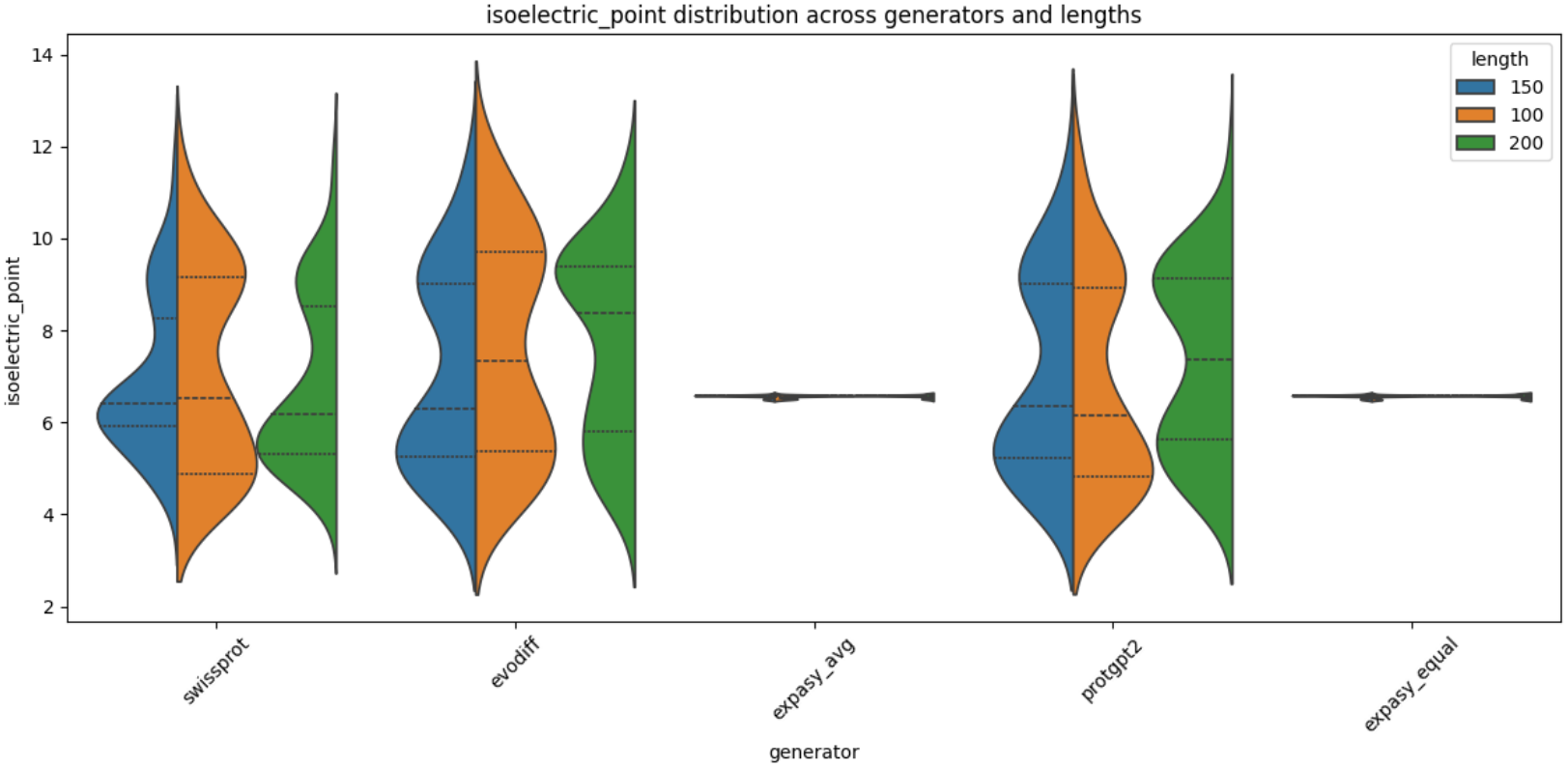
Wide acidic–basic variation is captured by Swissprot, EvoDiff, and ProtGPT2; Expasy models constrain pI values near neutrality

**Figure 13:**
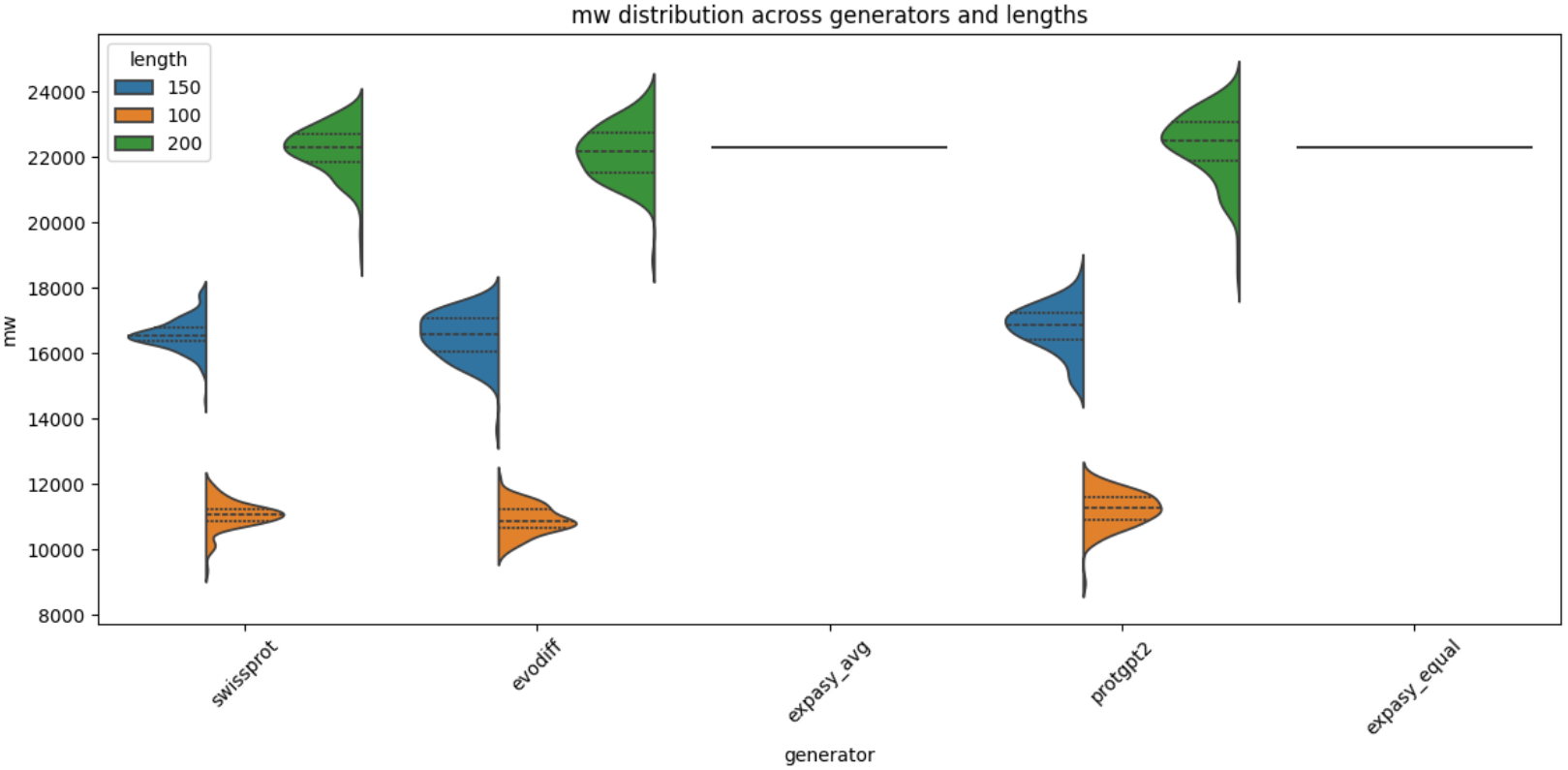
MW scales predictably with sequence length; variability distinguishes natural-like and ProtGPT2 outputs from flat Expasy controls.

### GRAVY (Hydropathy)

All generators favor hydrophilic sequences (negative GRAVY values). ProtGPT2 explores broader hydrophobicity, while Expasy-based outputs remain fixed. There are subtle differences: ProtGPT2 vs. Swissprot/EvoDiff are distinguishable by tails, Expasy models are trivially detectable due to lack of variance.

### Instability Index

Swissprot and EvoDiff cluster around 40–50 (moderately stable). ProtGPT2 shows extreme values, generating unstable outliers. Expasy distributions remain fixed near 35–40.

Potentially a strong detectability feature — ProtGPT2 outliers and Expasy flatness make these groups easy to distinguish from natural-like distributions.

### Isoelectric Point (pI)

Swissprot, EvoDiff, and ProtGPT2 span a wide acidic–basic range (pI 5–10). Expasy-based generators collapse to 6.5–7.0. Another potentially strong feature for detectability — Expasy is trivially separable, while ProtGPT2 shows sharper multimodal peaks, differentiable from Swissprot/EvoDiff.

### Molecular Weight (MW)

MW tracks tightly with length, as expected. Swissprot and EvoDiff reflect natural variability, ProtGPT2 yields slightly more spread, Expasy outputs remain fixed per length. Distributions by generator differ in variance; Expasy remains flat, making detection trivial.

### Statistical Analysis of Physico-chemical Features

An exploratory one-way ANOVA was conducted using mean physico-chemical properties (**Table 4**) for each source and nominal sequence-length combination. The analysis comprised 15 aggregated observations across five sequence sources, with three observations per source (degrees of freedom = 4, 10). Given the small number of aggregated observations and potential differences in within-source variance, these results should be interpreted alongside the descriptive distributions rather than as definitive evidence of sequence-level statistical differences.

**Table 4:** Statistical analysis of physico-chemical property differences across sequence sources using exploratory one-way ANOVA (unadjusted p-values)

| **Property** | **F-statistic** | **p-value** | **Interpretation** |
|---|---|---|---|
| Aromaticity | 8.78 | 0.0026 | Significant differences across generators |
| GRAVY (hydropathy) | 18.80 | 0.00012 | Strongly significant differences |
| Instability Index | 8.10 | 0.0035 | Significant differences |
| Isoelectric Point | 11.40 | 0.00096 | Strongly significant differences |
| Molecular Weight | 1.53 | 0.2653 | No significant difference (expected, since MW scales lin-early with sequence length rather than generator design) |

Notably, aromaticity, GRAVY, instability index, and isoelectric point all show statistically significant generator-dependent differences (p < 0.01). This supports the visual observation that these features can be used to distinguish models. Molecular weight shows no significant differences across generators, aligning with the expectation that MW is primarily dictated by sequence length rather than generative strategy. The statistical testing confirms that differences between generators are detectable for most physico-chemical properties. ProtGPT2 and Expasy-based methods deviate strongly from Swissprot/EvoDiff baselines, making them distinguishable both visually and statistically.

### Summary of Detectability without Machine Learning

Swissprot and EvoDiff produce overlapping, realistic distributions, making them less distinguishable from one another. ProtGPT2 generates detectable differences, especially in instability and hydrophobicity tails. Baselines Expasy_avg and Expasy_equal are trivially separable due to fixed property values. Differences are indeed detectable across generators, with ProtGPT2 producing broader and sometimes extreme values, and Expasy-based approaches collapsing to constants. These observations provide foundation for leveraging distributional signatures to distinguish between protein generation strategies.

## D Analysis 2 - Amino Acid Composition

We next assessed whether differences in amino acid (AA) usage are detectable across protein generators. Therefore, we compared average amino acid frequencies across models (Swissprot, EvoDiff, ProtGPT2, Expasy_avg, Expasy_equal) and lengths (100, 150, 200 residues). A heatmap summarizes generator × length profiles, and line plots show detailed distributions at each sequence length.

### Heatmap of Average Composition

The heatmap (**Figure 14**) highlights broad similarities in amino acid composition across generators, with conserved peaks in alanine (A), leucine (L), and valine (V), and troughs for cysteine (C) and tryptophan (W). Swissprot and EvoDiff closely match, indicating evolutionary realism. ProtGPT2 shows minor deviations (notably higher variance in S, R, and L). Expasy-based models produce static, near-uniform outputs by design. These composition profiles contain source-specific differences. Expasy generators are easily separable due to uniformity. ProtGPT2 introduces detectable differences compared to natural-like distributions.

**Figure 14:**
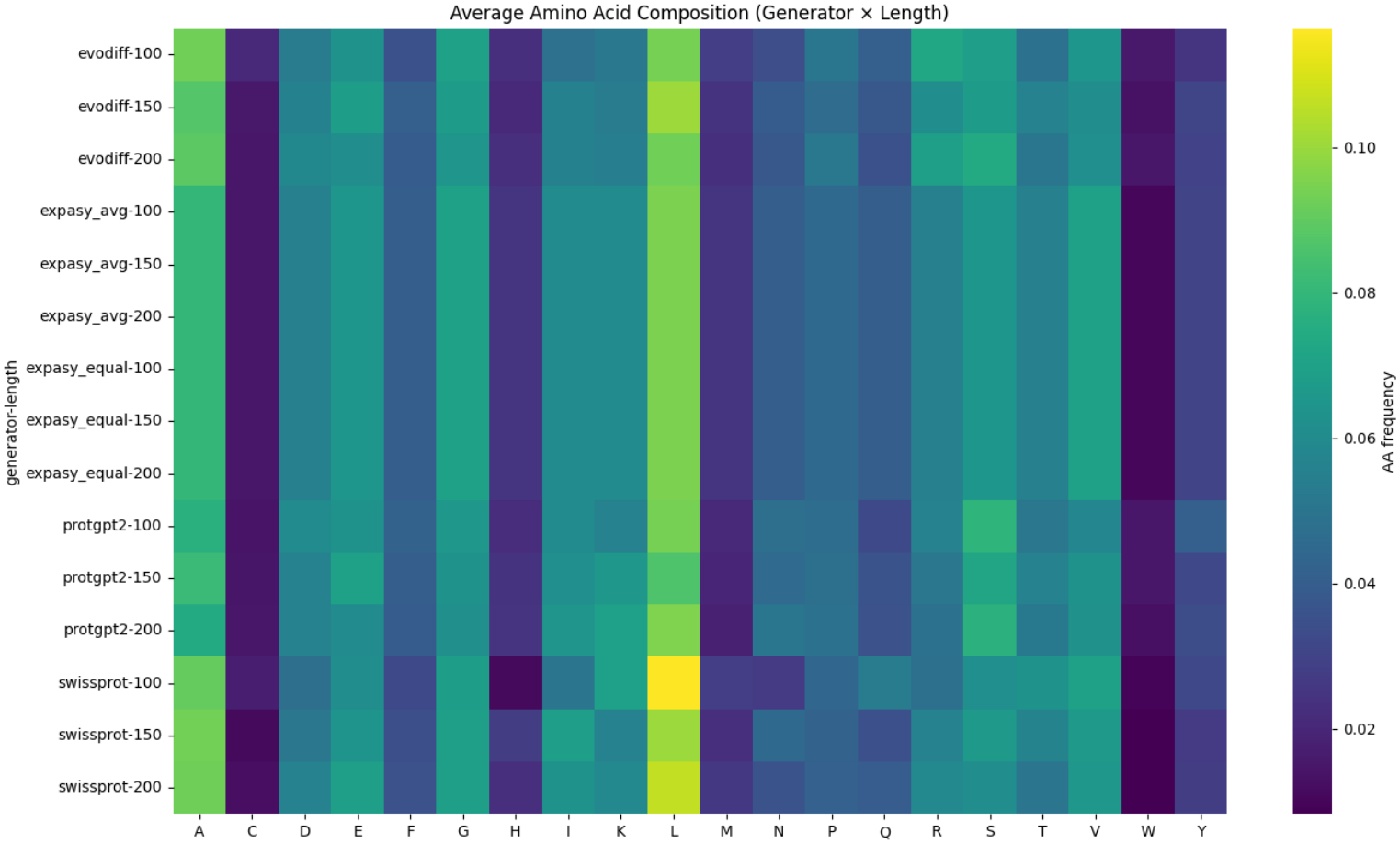
Average amino acid frequencies across generators and lengths. Swissprot and EvoDiff show natural-like distributions, ProtGPT2 introduces subtle shifts, while Expasy models produce flat, constrained patterns.

### Line Plots by Length

At 100 amino acids (aa) in length, profiles across generators generally track natural distributions (**Figure 15**), with Swissprot serving as the benchmark. ProtGPT2 diverges in lysine (K), serine (S), and glutamine (Q), producing slight overrepresentation. Expasy models produce smoothed patterns, lacking natural variance. For lengths of 150aa, all generators converge more closely with Swissprot patterns (**Figure 16**). ProtGPT2 still shows mild inflation of polar residues (S, Q, E). Expasy models remain flat, making them easy to distinguish. Profiles stabilize further at 200aa, with most generators following natural frequencies (**Figure 17**). ProtGPT2 retains mild deviations in lysine and serine. Expasy outputs again show minimal variability, unlike Swissprot/EvoDiff.

**Figure 15:**
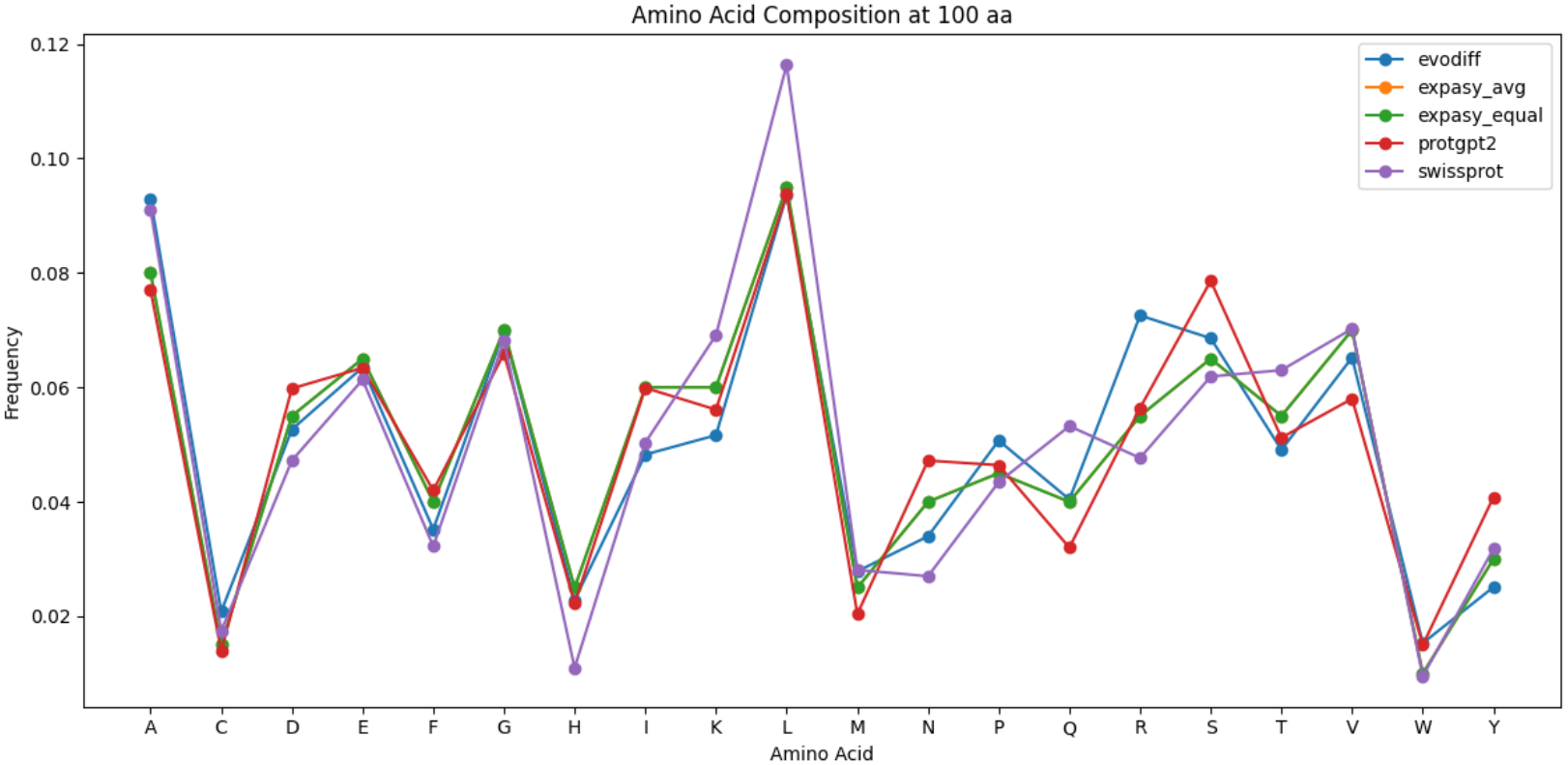
Amino acid composition at 100 residues. Swissprot and EvoDiff overlap closely, ProtGPT2 shows mild deviations in polar residues, and Expasy models remain smoothed and uniform.

**Figure 16:**
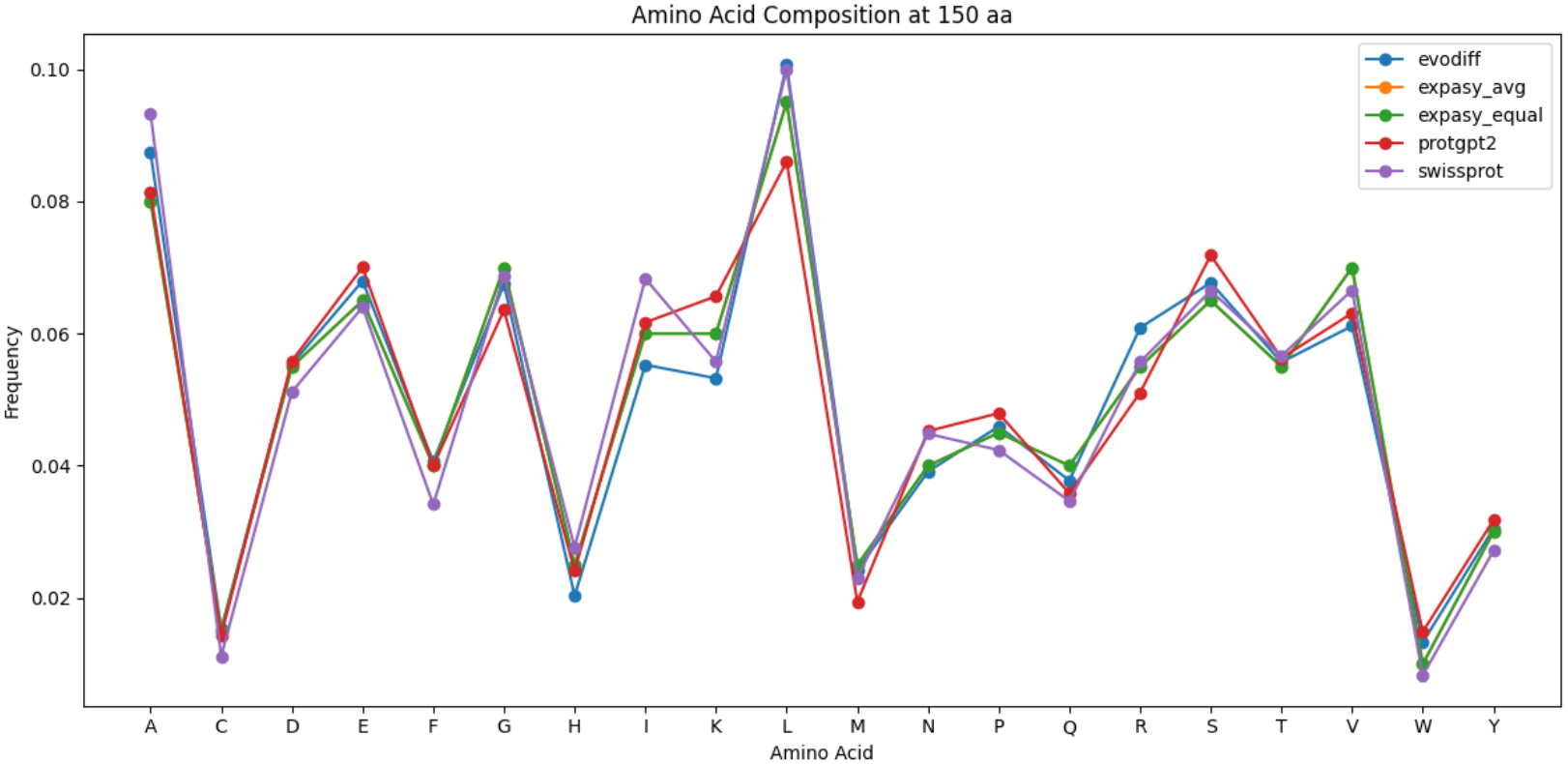
Amino acid composition at 150 residues. Generators converge more closely to natural profiles, but ProtGPT2 retains detectable biases, while Expasy models remain constrained.

**Figure 17:**
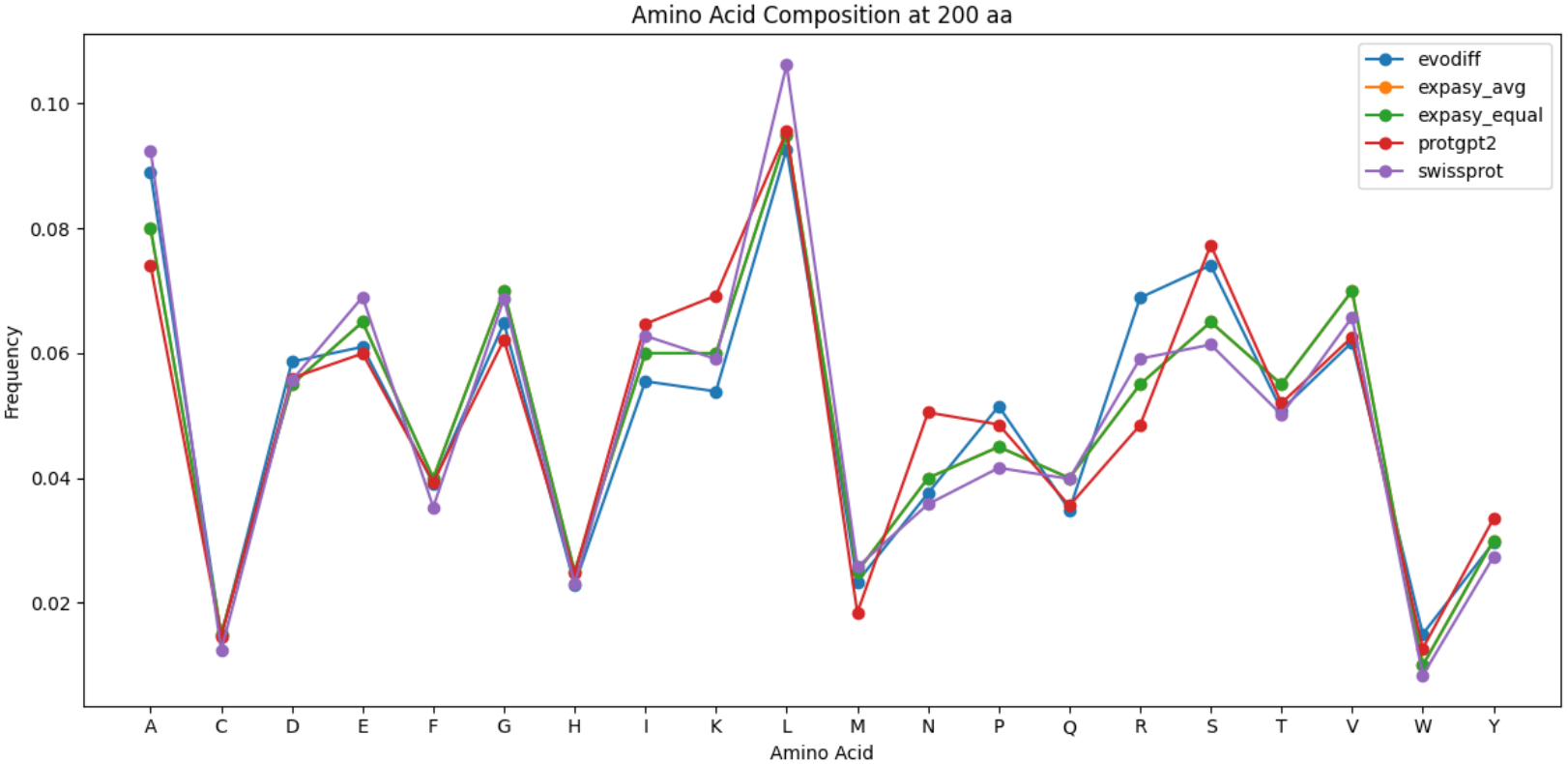
Amino acid composition at 200 residues. Swissprot and EvoDiff align tightly, ProtGPT2 again shows mild overrepresentation of polar residues, and Expasy models remain artificially flat.

### Summary Statistics

Most abundant residues: Alanine (A), leucine (L), and serine (S), with frequencies around 7–10%. The least abundant residues are Tryptophan (W) and cysteine (C), typically 1–2%. Regarding generator-dependent trends, Swissprot/EvoDiff maintain natural distributions with subtle length effects. ProtGPT2 exaggerates some polar residues, detectable across lengths. Expasy models fix frequencies, ignoring natural variability.

### Overall Interpretation

Swissprot and EvoDiff are nearly indistinguishable, indicating closer agreement with SwissProt under this representation. We note that this may show up later in our future studies, where we might see a challenge with distinguising between the two. ProtGPT2 is distinguishable due to subtle but consistent biases in polar residues. Expasy_avg and Expasy_equal are trivially separable, producing unrealistic flat distributions.

### Statistical Analysis of Amino Acid Composition

The chi-square values are retained as descriptive measures of compositional discrepancy because the comparisons use normalized frequencies rather than observed residue counts. These comparisons describe aggregate compositional similarity rather than statistical significance or biological realism. We compared each generator’s average amino acid composition to SwissProt using Jensen–Shannon distance (**Table 5**). This measure quantifies differences between probability distributions, with zero indicating identical distributions. These comparisons describe aggregate compositional similarity rather than statistical significance or biological realism.

**Table 5:** Descriptive analysis of amino acid composition compared to the SwissProt reference.

| **Generator** | **JSD** | *χ*<sup>2</sup> | **Interpretation** |
|---|---|---|---|
| EvoDiff | 0.042 | 0.016 | Very close to SwissProt, with relatively small differences in average amino acid composition compared to Prot-GPT2. |
| Expasy_avg | 0.029 | 0.007 | Nearly identical to SwissProt in aggregate composition, but artificially flat with constrained variability. |
| Expasy_equal | 0.029 | 0.007 | Same as Expasy_avg, trivially constrained despite low compositional distance from SwissProt. |
| ProtGPT2 | 0.053 | 0.023 | Largest compositional distance; subtle shifts are detectable in amino acid usage, reflecting differences in the sampled output distribution. |

Among the learned generators, EvoDiff exhibits the smallest compositional distance from SwissProt. ProtGPT2 shows the largest distance (JSD = 0.053), with subtle shifts in amino acid usage. Although the Expasy controls exhibit lower compositional distances, their constrained variability distinguishes them from the natural reference. These findings illustrate that similarity in average composition does not necessarily imply similarity across the broader sequence distribution.

## E Analysis 3 - ESM-2 Embeddings

We compared ESM-2 embeddings of generated and natural sequences, to investigate whether latent representations from protein language models can detect differences between generators. Analyses included cosine similarity, hierarchical clustering, UMAP, and PCA projections.

### Cosine Similarity Heatmap

Pairwise cosine similarity between dataset centroids is uniformly high (>0.87), indicating overall resemblance across all generators (**Figure 18**). Swissprot datasets (100, 150, 200 aa) cluster closely together, but at slightly lower similarity ( 0.90–0.93) to Expasy models, reflecting their constrained outputs. EvoDiff and ProtGPT2 remain highly similar to each other (>0.97) and to Swissprot. Differences are subtle but detectable: Swissprot centroids form a distinct group, while Expasy models separate due to lower similarity.

**Figure 18:**
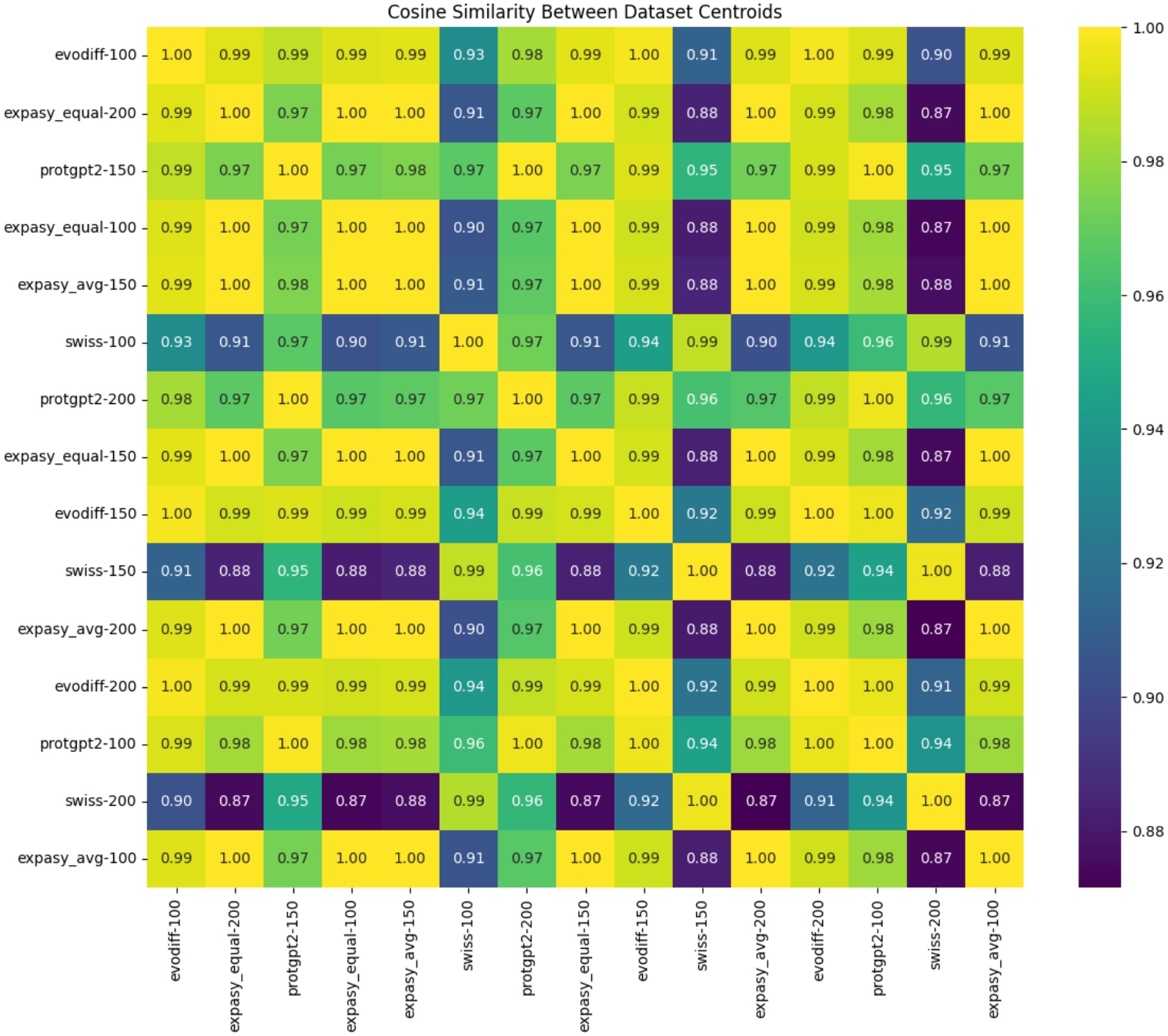
Pairwise cosine similarity between dataset centroids displayed in a heatmap. Swissprot clusters tightly, EvoDiff and ProtGPT2 are highly similar, while Expasy models show lower similarity and form a separate group.

### Hierarchical Clustering

Dendrograms (**Figure 19**) show clear grouping where Swissprot sequences form their own tight cluster. EvoDiff and ProtGPT2 cluster together, overlapping with Swissprot but distinct from Expasy. Expasy_avg and Expasy_equal cluster separately, reflecting their artificial flattening. We conclude this implies that the embedding space captures biologically relevant groupings, with Swissprot closer to evolutionary and generative models than to deterministic Expasy controls.

**Figure 19:**
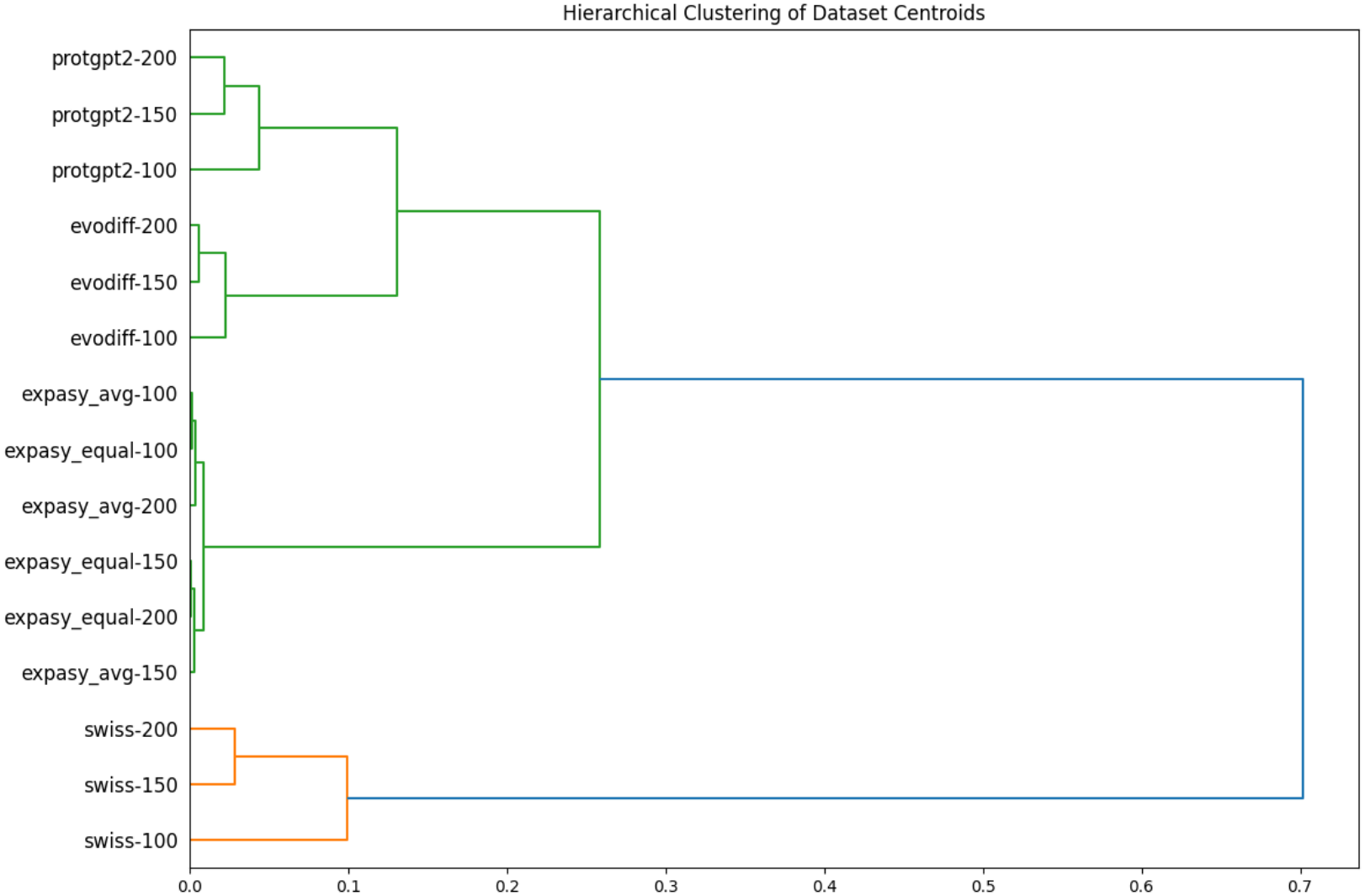
Clustering of dataset centroids based on embedding similarity, illustrated using a dendogram. Swissprot clusters separately but close to EvoDiff and ProtGPT2, while Expasy_avg and Expasy_equal form distinct branches.

### UMAP Projection

As shown in (**Figure 20**), UMAP clusters are visually separable in the 2D space. Notably, Swissprot sits distinctly but near EvoDiff and ProtGPT2. EvoDiff and ProtGPT2 overlap, suggesting similar embedding structure. Expasy models occupy a distant, separate region. The UMAP highlights that Expasy embeddings are systematically different, while ProtGPT2/EvoDiff align more closely with natural proteins.

**Figure 20:**
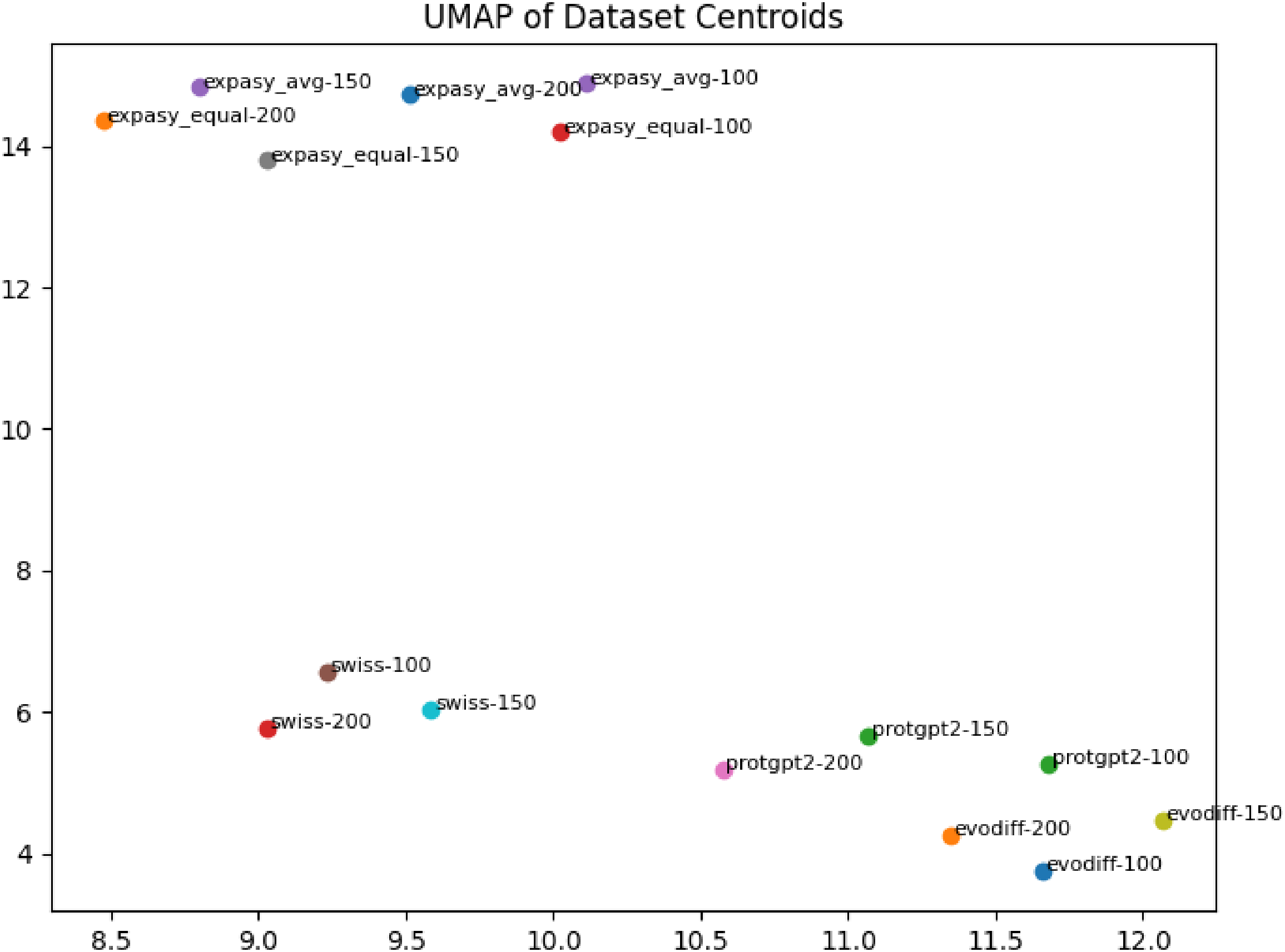
Low-dimensional embedding of dataset centroids using UMAP. Swissprot points are distinct but near EvoDiff and ProtGPT2, whereas Expasy models cluster apart, highlighting their divergence.

### PCA Projection

PCA reinforces the UMAP findings (**Figure 21**). Swissprot points separate cleanly along PC1, away from Expasy. EvoDiff and ProtGPT2 sit closer to Swissprot than Expasy, but still form distinct subgroups. Another implication we observed is that even in linear space, embedding variation allows differentiation of natural vs. synthetic vs. deterministic outputs.

**Figure 21:**
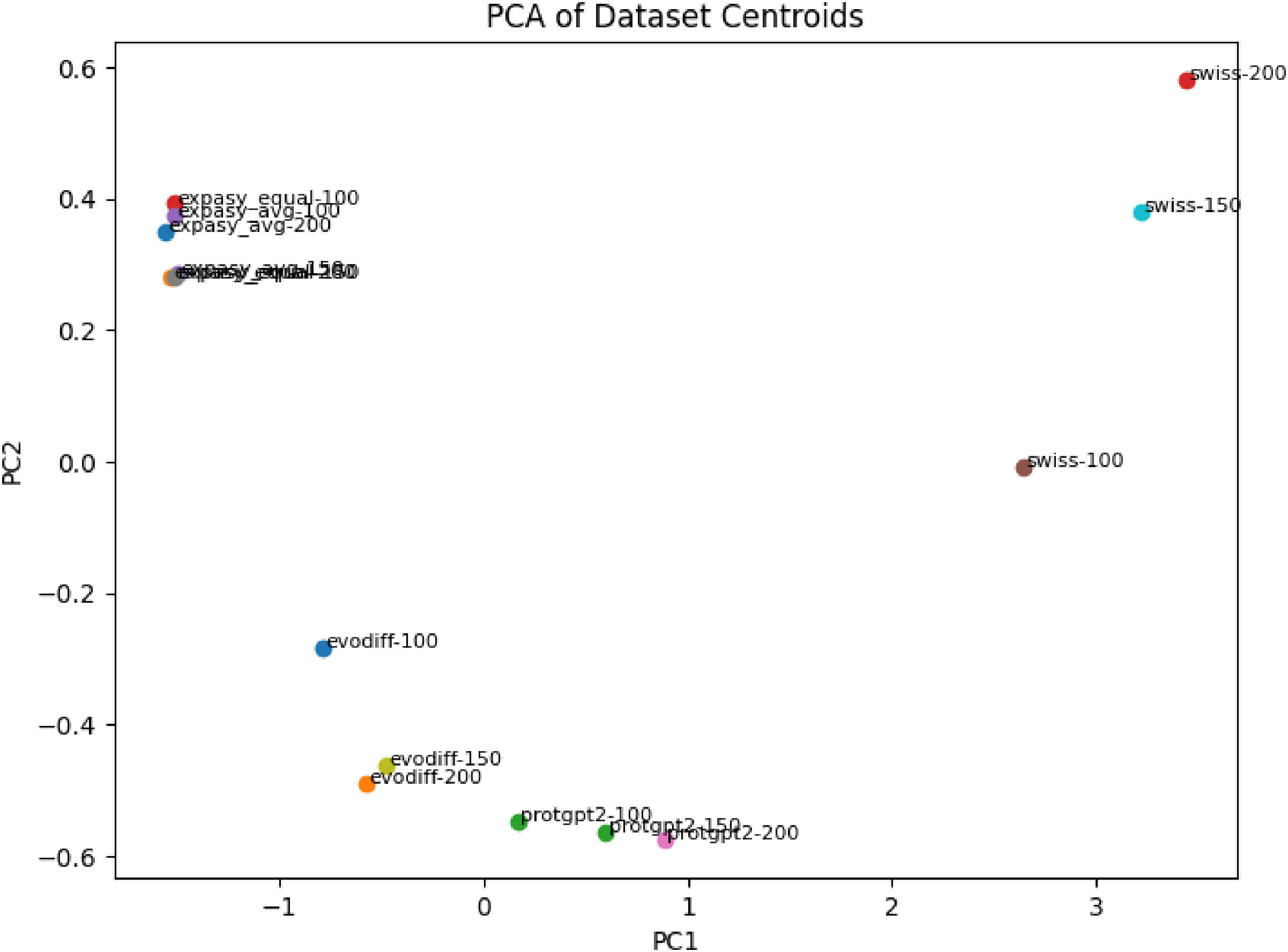
Principal component analysis (PCA) of dataset centroids. Swissprot separates clearly from Expasy models along PC1, with EvoDiff and ProtGPT2 forming intermediate but natural-like clusters.

### Quantitative Similarity to Swissprot

**Table 6** shows the highest centroid similarity to SwissProt for ProtGPT2, followed by EvoDiff. The Expasy RandSeq controls have lower similarity.

**Table 6:** Centroid similarity of generated sequences compared to SwissProt.

| **Generator** | **Similarity range to SwissProt** |  |
|---|---|---|
| EvoDiff | 0.912–0.933 |  |
| ProtGPT2 | 0.955–0.959 |  |
| Expasy_avg | 0.872–0.905 |  |
| Expasy_equal | 0.875–0.905 |  |
| **Generator** | **Length** | **Similarity to SwissProt** |
| EvoDiff | 100 | 0.9333 |
| EvoDiff | 150 | 0.9234 |
| EvoDiff | 200 | 0.9123 |
| ProtGPT2 | 100 | 0.9589 |
| ProtGPT2 | 150 | 0.9549 |
| ProtGPT2 | 200 | 0.9566 |
| Expasy_avg | 100 | 0.9053 |
| Expasy_avg | 150 | 0.8848 |
| Expasy_avg | 200 | 0.8716 |
| Expasy_equal | 100 | 0.9046 |
| Expasy_equal | 150 | 0.8832 |
| Expasy_equal | 200 | 0.8747 |

### Overall Interpretation

Swissprot embeddings form the baseline natural cluster. EvoDiff and ProtGPT2 align closely with SwissProt in ESM-2 space, although the sources remain separable. Expasy_avg and Expasy_equal still deviate strongly, clustering apart with reduced similarity. From this we concluded that ESM-2 embeddings provide insights of deeper differences between generators which can be detectable at the latent representation level. EvoDiff and ProtGPT2 capture natural-like embedding structures, while Expasy-based models diverge due to their constrained, non-natural outputs.

## F Analysis 4 - Exploratory Within-Source Length Prediction

Separate logistic-regression, random-forest, and SVM classifiers were fit within each source to predict sequence length (100, 150, or 200 residues). This task measures length separability within a source rather than generator attribution. No held-out split or cross-validation was used. The reported scores therefore describe in-sample separability and do not estimate generalization. SwissProt showed the strongest separation between length groups, followed by EvoDiff and ProtGPT2. RandSeq controls were near chance **Table 7** and **Figures 22, 23 and 24**.

**Figure 22:**
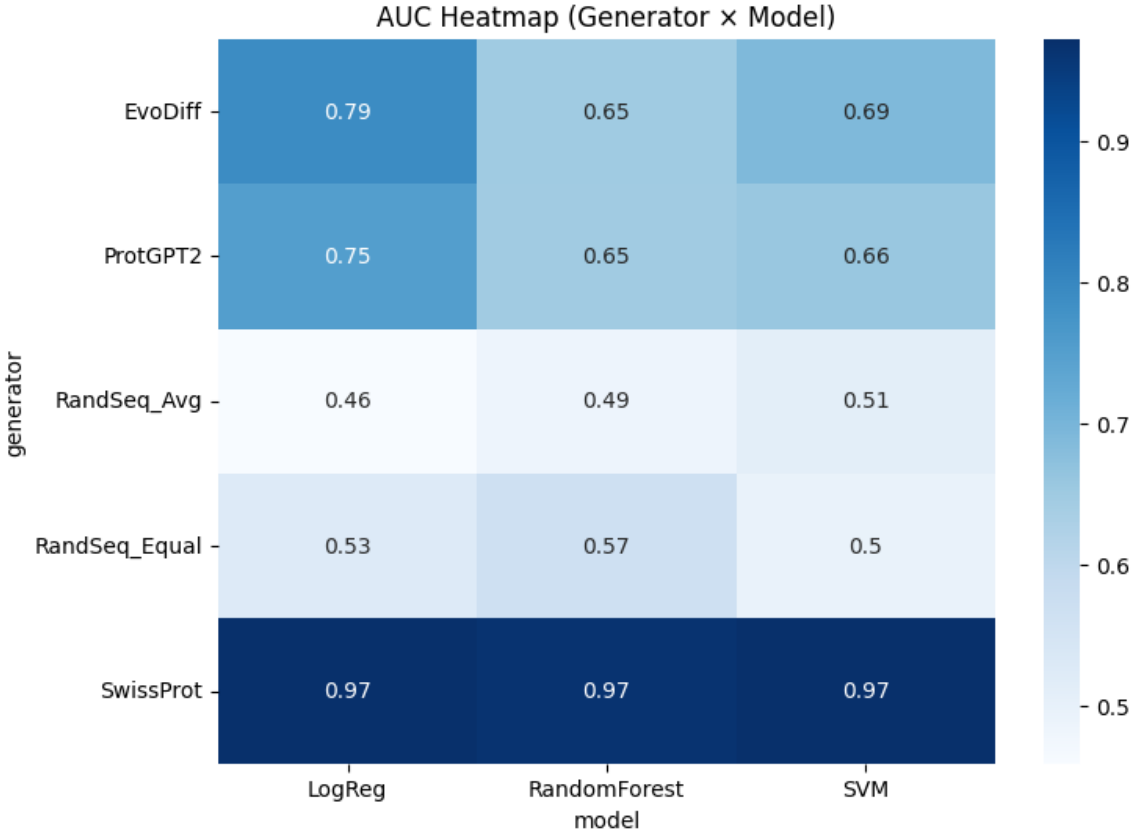
Exploratory AUC for within-source prediction of sequence length.

**Figure 23:**
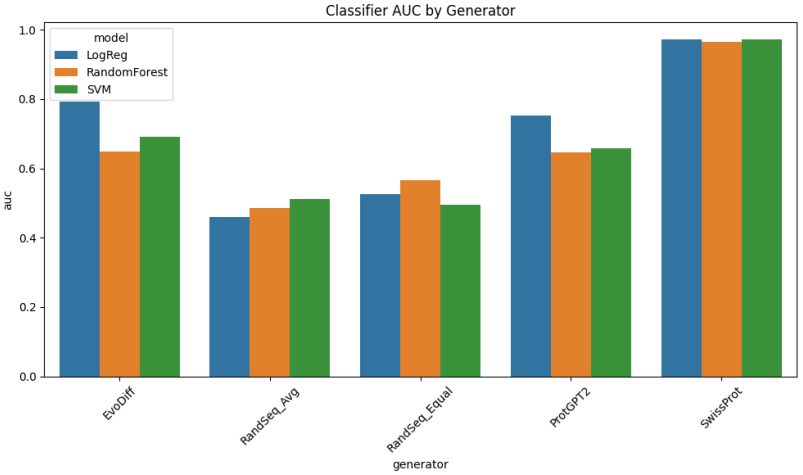
Within-source length-prediction AUC by classifier.

**Figure 24:**
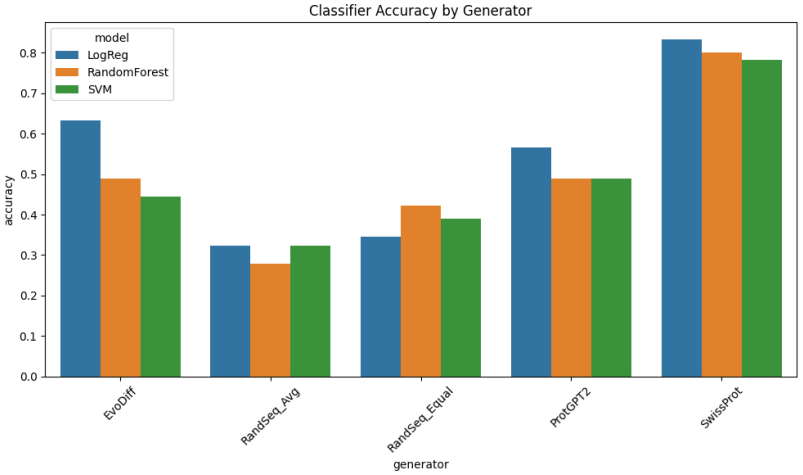
Within-source length-prediction accuracy by classifier.

**Figure 25:**
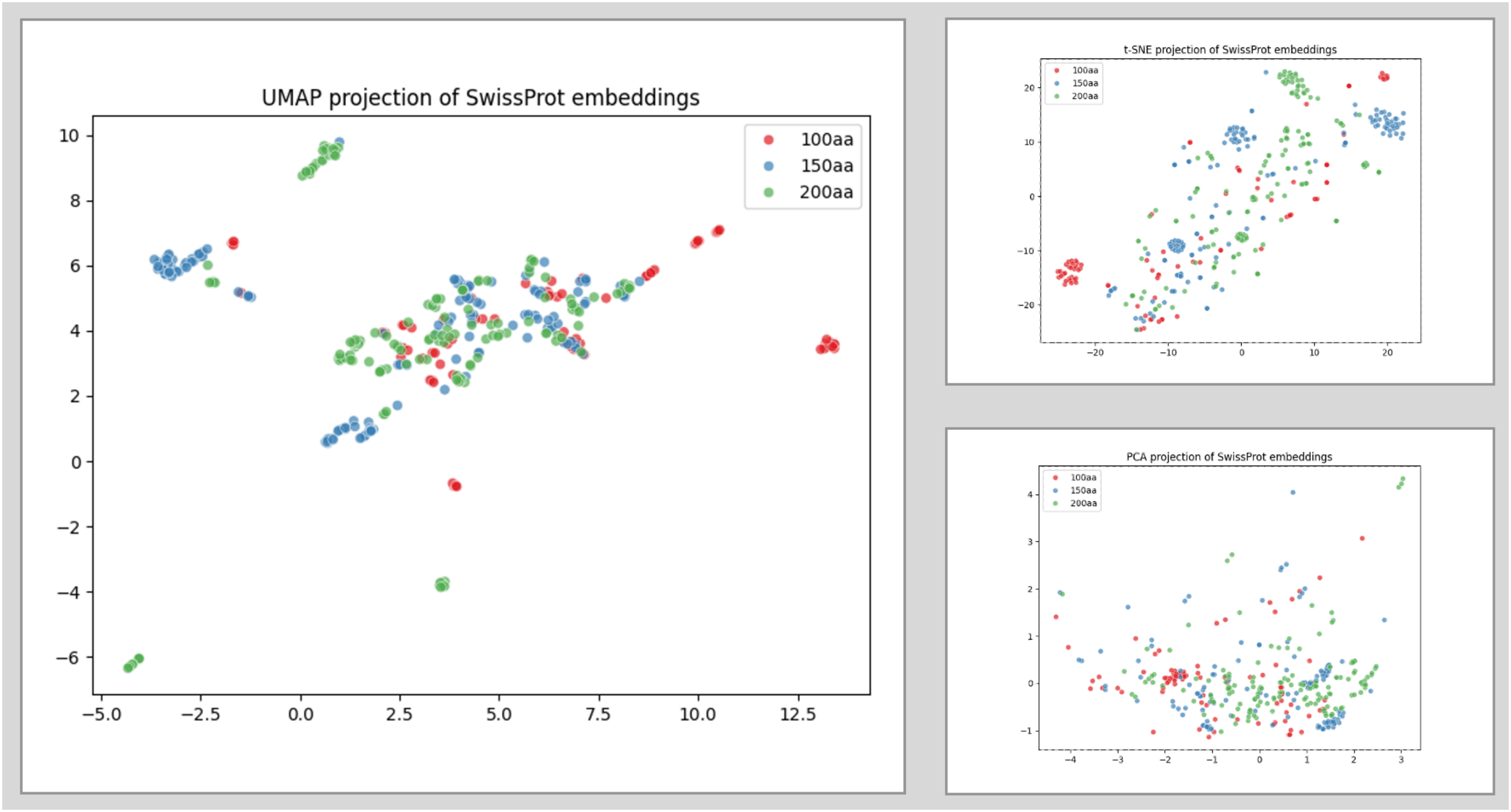
UMAP projection of SwissProt ESM-2 embeddings, colored by sequence length (100, 150, and 200 residues).

**Figure 26:**
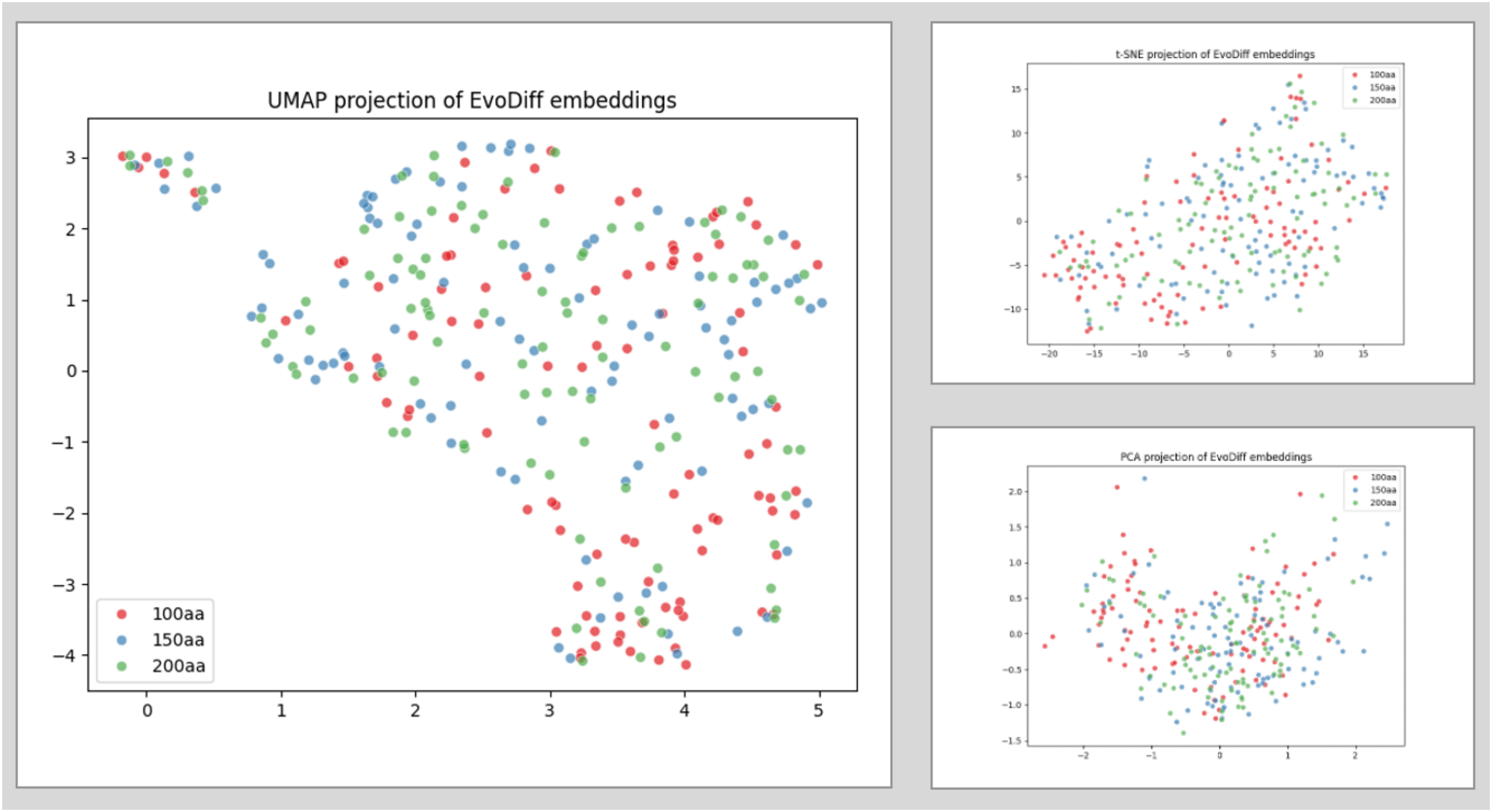
UMAP projection of EvoDiff ESM-2 embeddings, colored by sequence length (100, 150, and 200 residues).

**Figure 27:**
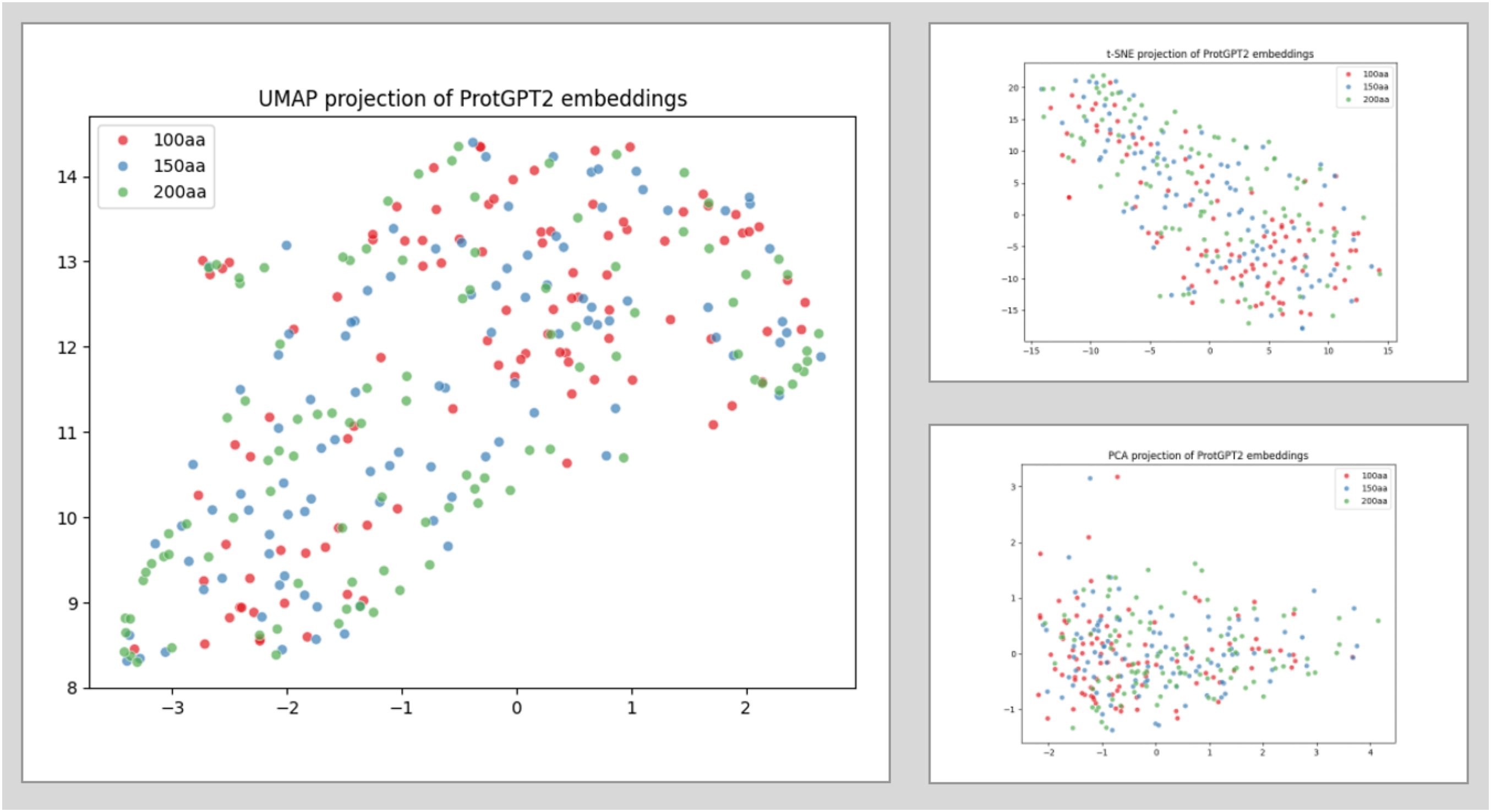
UMAP projection of ProtGPT2 ESM-2 embeddings, colored by sequencelength (100, 150, and 200 residues).

**Figure 28:**
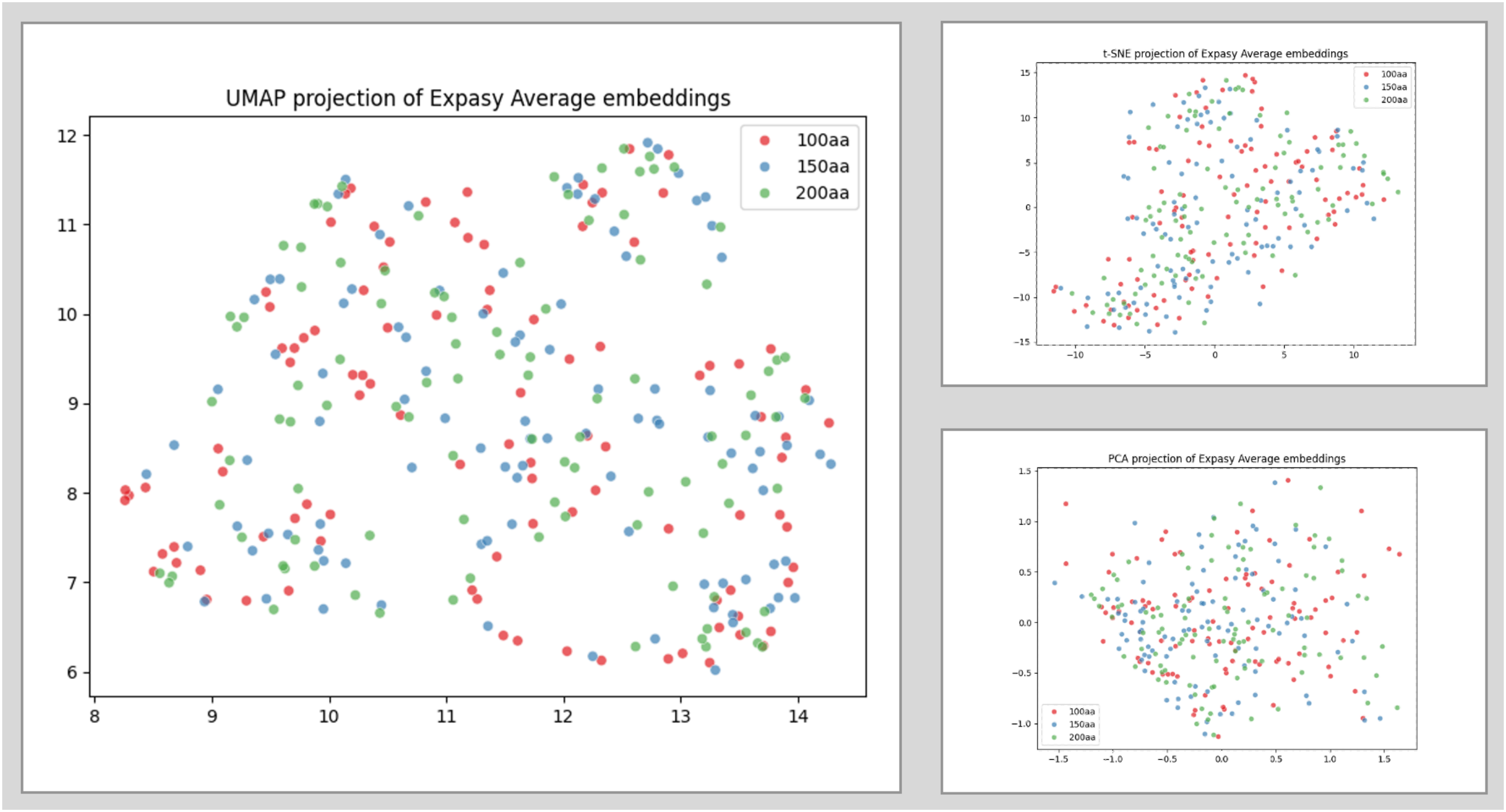
UMAP projection of Expasy_Avg ESM-2 embeddings, colored by sequence length (100, 150, and 200 residues).

**Figure 29:**
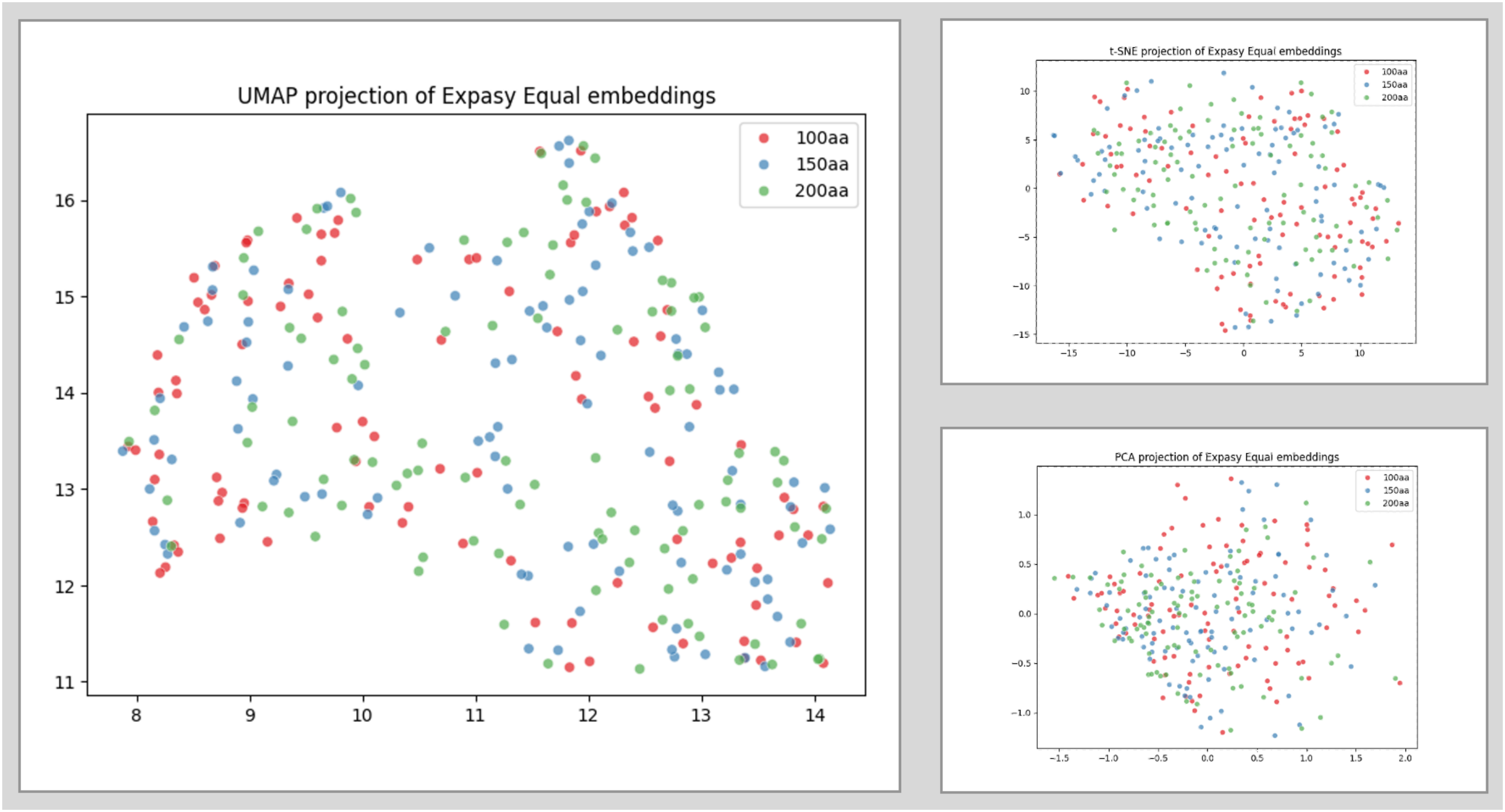
UMAP projection of Expasy_Equal ESM-2 embeddings, colored by sequence length (100, 150, and 200 residues).

**Table 7:**
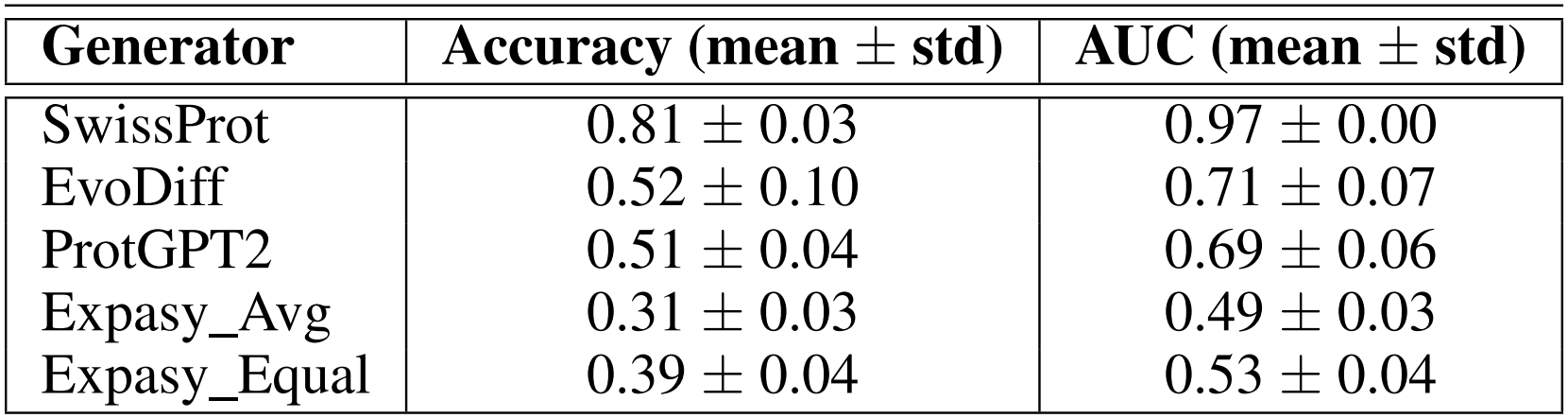
Exploratory in-sample length-classification performance within each sequence source (mean ± standard deviation across classifiers)

## G Extended Limitations and Future Directions

This study is limited to two unconditional sequence generators and a fixed SwissProt reference. Generalization across independent generation runs, decoding configurations, sequence lengths, and additional architectures remains an area for future investigation. Structure-conditioned models such as RFdiffusion and Chroma warrant further study. Additionally, the separation observed in ESM-2 space may partly reflect biases inherent to pretrained protein language model representations. Future work should examine alternative representations, stricter sequence identity thresholds, and family-held-out evaluations. Experimental validation could further establish whether detectability relates to folding or function.

## Notes

https://github.com/Consequence-Lab/2026-NeurIPS-GEM-ProteinDetectability

### Competing Interest Statement

The authors have declared no competing interest.

